# Spatial Reprogramming of Intrahepatic Drug Trafficking by Ferritin Nanocarriers Mitigates Tacrine-Induced Hepatotoxicity

**DOI:** 10.64898/2026.12.26.776830

**Authors:** Hanqing Zhao, Ruofei Zhang, Xuehui Chen, Zixia Zhang, Zheao Zhang, Xiyun Yan, Kelong Fan

**Author notes:** Corresponding authors: Ruofei Zhang, Xiyun Yan, Kelong Fan. (R.Z.); (X.Y.); (K.F.). Hanqing Zhao and Ruofei Zhang contributed equally to this work.

## Abstract

Systemically administered nanocarriers are often captured by the liver, yet how intrahepatic trafficking shapes payload metabolism and toxicity remains unclear. Here we used tacrine-loaded human heavy-chain ferritin nanocages (HFn-Tac) to investigate how intrahepatic drug trafficking influences hepatotoxicity. At the same tacrine-equivalent intravenous dose, HFn-Tac prolonged plasma half-life from 2.06 to 5.04 h and increased exposure 168.5-fold versus free tacrine. Despite higher hepatic exposure, HFn-Tac improved acute tolerability and reduced transaminase elevations and histological liver injury. Fluorescent HFn tracking revealed predominant uptake by Kupffer cells, limiting tacrine access to hepatocytes. A smaller fraction entered hepatocytes and was routed to lysosomes, delaying the cytosolic availability of tacrine and reducing 1-hydroxy-tacrine formation. Kupffer cell depletion redistributed HFn towards hepatocytes, increased tacrine metabolism and aggravated liver injury, confirming the protective role of cellular spatial segregation. HFn-Tac also increased brain tacrine exposure and acetylcholinesterase inhibition, improved behaviour in a scopolamine-induced cholinergic-deficit model and produced favorable trends in APP/PS1 mice. These findings establish intrahepatic spatial segregation as a mechanism by which ferritin nanocarriers reduce metabolism-associated hepatotoxicity while maintaining therapeutic exposure.

## 1. Introduction

Drug-induced liver injury (DILI) is often governed not only by how much drug reaches the liver, but also by whether the drug gains access to hepatocyte metabolic machinery. As the principal organ for xenobiotic metabolism and clearance, the liver converts many compounds through cytochrome P450 (CYP450) enzymes into reactive or toxic metabolites that can form covalent adducts, trigger oxidative stress, and ultimately cause hepatocyte death and inflammation[1–4]. This metabolism-dependent vulnerability makes DILI a major cause of late-stage clinical trial failures and post-marketing drug withdrawals, accounting for nearly one-third of such cases[1, 5, 6]. Tacrine (Tac), the first FDA-approved acetylcholinesterase inhibitor for Alzheimer’s disease (AD), exemplifies this dilemma[7]. Although Tac provided modest cognitive benefits, its clinical use was limited by dose-dependent hepatotoxicity, with nearly half of treated patients experiencing elevated aminotransferase levels[8–10]. Tac itself is pharmacologically active as an acetylcholinesterase inhibitor, so retaining the parent drug can preserve the intended cholinergic mechanism while reducing exposure to metabolites implicated in liver injury. After oral administration, Tac undergoes extensive first-pass metabolism by hepatic CYP450 enzymes. Although its exact toxic mechanism remains incompletely defined, CYP450-mediated formation of hydroxylated tacrine metabolites and quinone methide-like intermediates has been implicated in Tac-associated lipid peroxidation and oxidative damage[11–13].

Nanocarriers have emerged as versatile platforms for modulating drug pharmacokinetics, enhancing tissue-specific delivery, and protecting labile payloads. However, intravenously administered nanomedicines are frequently sequestered by the mononuclear phagocyte system (MPS), with the liver acting as a dominant sink. Depending on size, charge, and surface chemistry, approximately 30–99% of injected nanoparticles can accumulate in hepatic tissue, raising concerns that hepatic deposition may increase metabolic burden and exacerbate drug-induced hepatotoxicity[14, 15]. Although polyethylene glycol (PEG) surface modification is widely used to reduce hepatic uptake, recent studies have highlighted immunogenicity, altered biodistribution, and safety issues associated with PEGylation[16–19]. These limitations underscore the need for a more nuanced understanding of hepatic nanoparticle trafficking and its toxicological consequences.

Despite frequent hepatic accumulation, how nanoparticle localization within the liver determines toxicological outcomes remains poorly defined. A key unresolved question is whether hepatic nanoparticle deposition increases hepatocyte exposure to toxic payloads or, conversely, redistributes payloads away from metabolically vulnerable hepatocytes. The liver is composed of parenchymal hepatocytes (>60% of liver cells) and diverse non-parenchymal cells (NPCs), including liver sinusoidal endothelial cells (LSECs, 10–20%), Kupffer cells (KCs, ∼5%), and lymphocytes[20]. Hepatocytes are the principal site of drug metabolism and are highly susceptible to toxic metabolic insults, whereas nanoparticles often preferentially accumulate in phagocytic KCs. However, the consequences of KC-biased nanoparticle sequestration for payload metabolism and hepatotoxicity remain insufficiently understood.

Among protein-based nanocarrier platforms, human heavy-chain ferritin (HFn) is a structurally robust and biocompatible nanocage capable of encapsulating small-molecule therapeutics[21]. Its capacity to cross the blood-brain barrier via transferrin receptor 1 (TfR1)-mediated transcytosis underscores its promise for central nervous system drug delivery[22]. Here, we use Tac-loaded HFn nanocages (HFn-Tac) to determine whether cellular and subcellular trafficking within the liver can decouple hepatic drug accumulation from hepatotoxicity. Tracking of fluorescently labeled HFn showed preferential uptake by KCs, thereby limiting Tac access to hepatocytes. A smaller HFn-associated fraction entered hepatocytes and was routed to lysosomes, delaying the cytosolic availability of Tac and reducing 1-OH-Tac formation. Metabolite profiling, cellular injury assays, imaging analyses, and KC-depletion experiments together establish a spatial-segregation mechanism in which HFn nanocarriers redirect intrahepatic drug fate at both cellular and subcellular levels. These findings identify KCs as key modulators of intrahepatic nanoparticle trafficking and demonstrate that physiological hepatic clearance pathways can be leveraged to reduce metabolism-associated drug toxicity (Fig. 1). HFn-Tac also retained AChE-inhibitory activity and increased brain Tac exposure, indicating that the trafficking strategy reduced hepatic injury without compromising pharmacological function.

**Figure 1.**
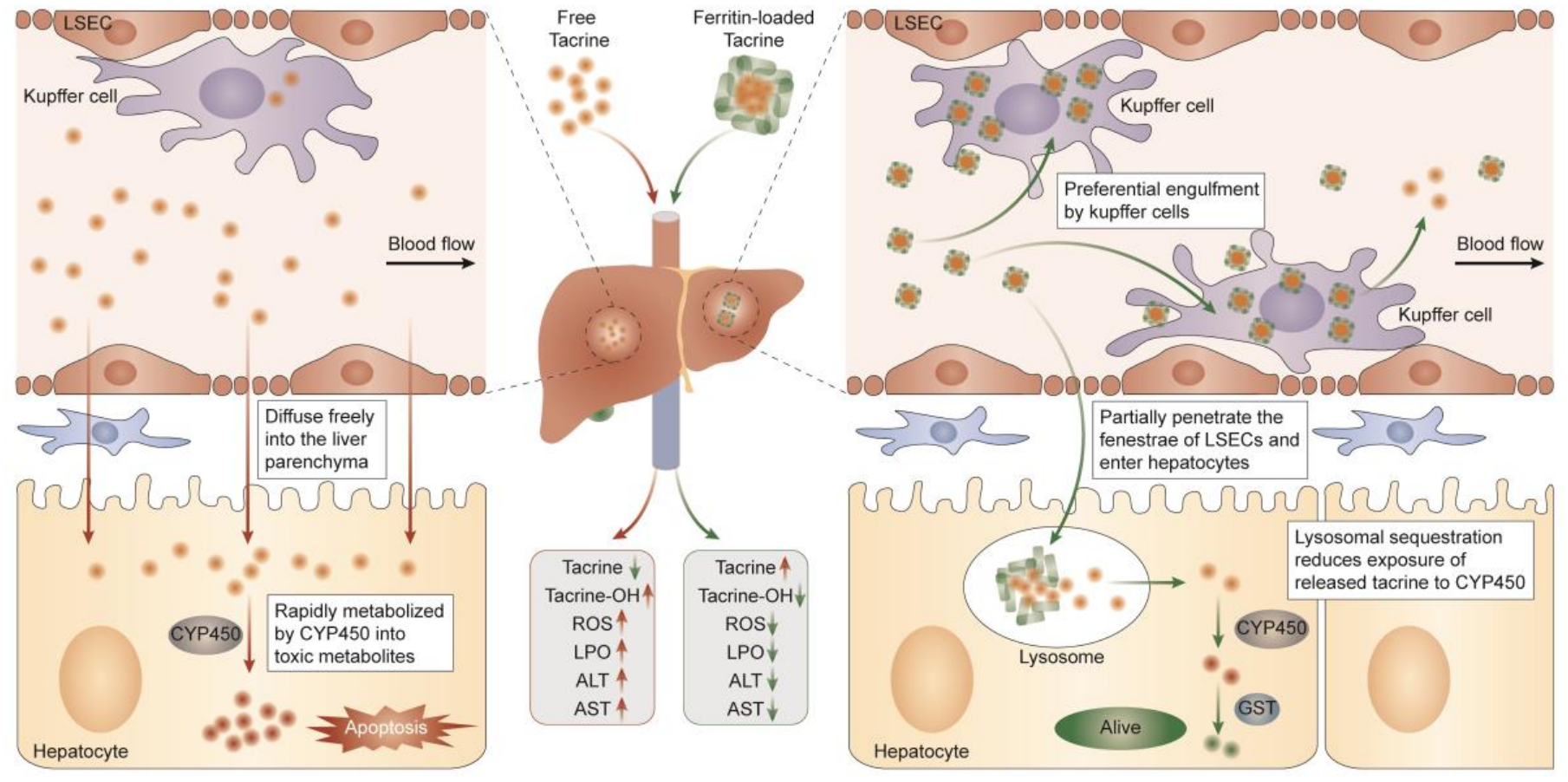
Proposed mechanism of HFn-Tac-mediated spatial regulation of intrahepatic drug trafficking. After intravenous administration, HFn-Tac is taken up predominantly by Kupffer cells, thereby limiting Tac access to hepatocytes. A smaller fraction reaches hepatocytes, where the ferritin component is routed to lysosomes. This cellular and subcellular redistribution delays the cytosolic availability of Tac, reduces CYP450-associated metabolic conversion, and attenuates downstream hepatocellular injury.

## 2. Results

### 2.1. Ferritin encapsulation attenuates tacrine-induced hepatotoxicity

Tac was loaded into HFn nanocages using a temperature-mediated method[23], yielding 132.45 ± 7.34 Tac molecules per nanocage. Encapsulation did not alter HFn morphology, assembly state, hydrodynamic size or secondary structure (Supplementary Figs. 2A–C, E and 3A,B), or its binding to TfR1 (Supplementary Fig. 2D). Structural characterization detected no evidence of a covalent Tac–HFn interaction (Supplementary Figs. 2E and 3C and Supplementary Table 3), consistent with non-covalent loading. Tac release was temperature-dependent and largely pH-independent, approaching completion by approximately 5 h at 37 °C and 17 h at 25 °C under the tested in vitro conditions (Supplementary Figs. 2F,G). HFn-Tac retained AChE inhibitory activity comparable to free Tac (Supplementary Fig. 2H).

To evaluate in vivo toxicity, HFn-Tac was intravenously administered to mice. Ferritin encapsulation significantly improved acute tolerability, increasing the operational LD_0_ by approximately fourfold relative to free Tac (Fig. 2A). In line with the known hepatotoxic liability of tacrine[8, 24], intravenous injection of free Tac (i.v., 2.5 mg kg^−1^) and oral administration of free Tac (p.o., 2.5 mg kg^−1^) induced a pronounced increase in serum alanine aminotransferase (ALT) and aspartate aminotransferase (AST) levels (Figs. 2B–C). By contrast, HFn-Tac at the same Tac-equivalent dose resulted in lower transaminase levels. At a higher dose (10 mg kg^−1^), mortality in the intravenous free-Tac group precluded a reliable biochemical comparison. HFn-Tac maintained near-baseline ALT and AST levels at the same intravenous dose and produced lower transaminase elevations than oral free Tac under the tested dose settings (Figs. 2D–E). Upon daily administration for 28 consecutive days, mice treated with HFn-Tac exhibited consistently reduced serum transaminase levels compared to those receiving free Tac (Figs. 2F–I). Histological analyses corroborated these biochemical findings, revealing markedly attenuated hepatic injury in the HFn-Tac group, characterized by reduced cytoplasmic vacuolization, nuclear pyknosis, cell boundary disruption, and inflammatory infiltration (Figs. 2J–K). These results demonstrate that ferritin encapsulation alleviates tacrine-induced hepatotoxicity in vivo.

**Figure 2.**
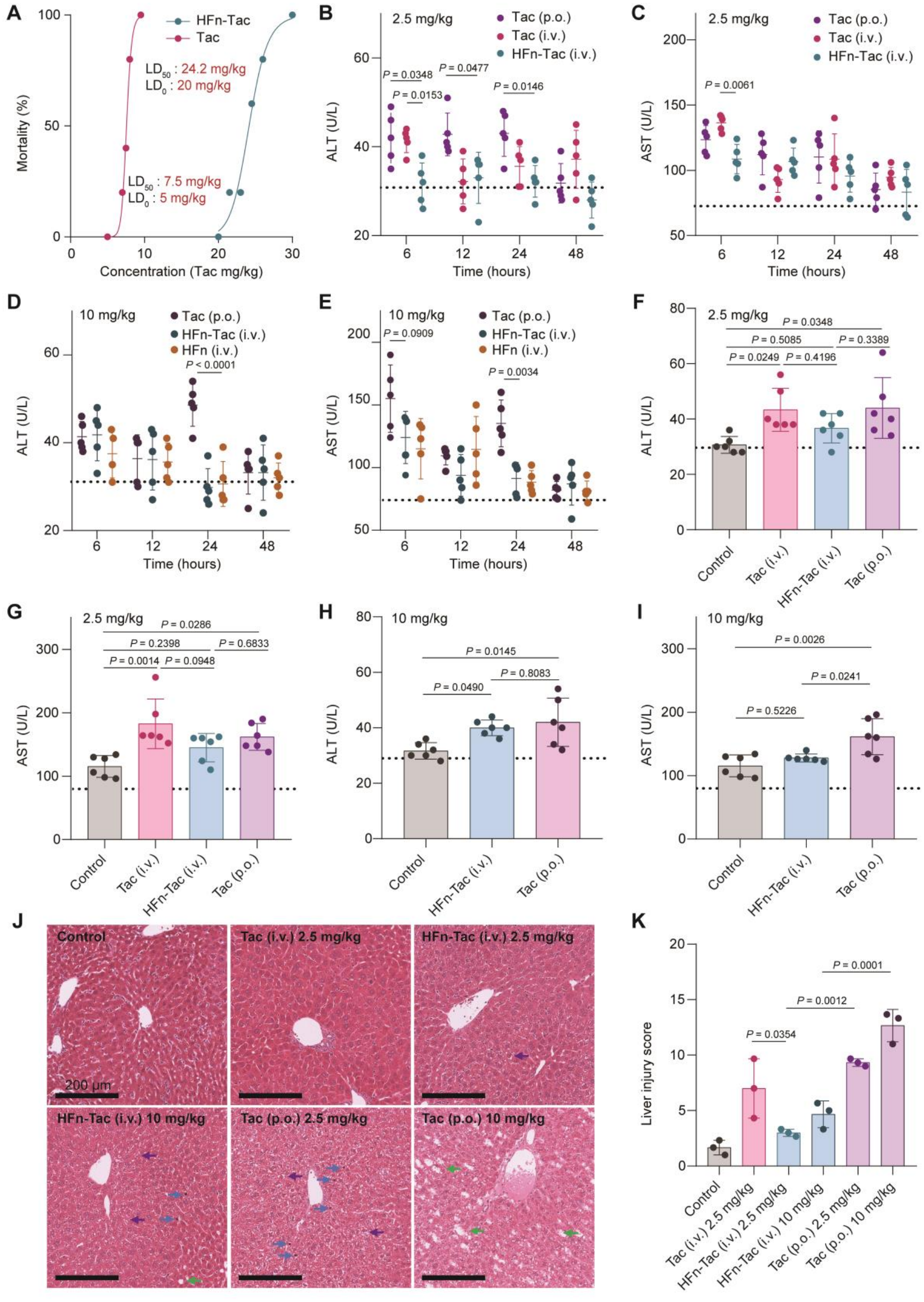
In vivo assessment of tacrine-induced liver injury after ferritin encapsulation. (**A**) Dose-dependent mortality and estimated LD_50_ values of free Tac and HFn-Tac after intravenous administration (n = 5). (**B–E**) Serum ALT and AST levels after single-dose administration of free Tac or HFn-Tac (n = 5): **B**, ALT at 2.5 mg kg^−1^; **C**, AST at 2.5 mg kg^−1^; **D**, ALT at 10 mg kg^−1^; **E**, AST at 10 mg kg^−1^. (**F–I**) Serum ALT and AST levels after daily administration of free Tac or HFn-Tac for 28 consecutive days (n = 6): **F**, ALT at 2.5 mg kg^−1^; **G**, AST at 2.5 mg kg^−1^; **H**, ALT at 10 mg kg^−1^; **I**, AST at 10 mg kg^−1^. (**J**) Representative H&E-stained liver sections showing histopathological changes after repeated administration. Purple arrows indicate cytoplasmic vacuolization; blue arrows indicate nuclear shrinkage and pyknosis; green arrows indicate blurred cell boundaries. Scale bar, 200 µm. (**K**) Histopathological scoring of liver injury (n = 3). Dashed lines indicate normal reference values. P values were calculated using one-way ANOVA with Tukey’s posttests (**F–I**, **K**) or two-way ANOVA with Bonferroni correction (**B–E**). ***P < 0.001, **P < 0.01, and *P < 0.05. ns, not significant.

**Figure 3.**
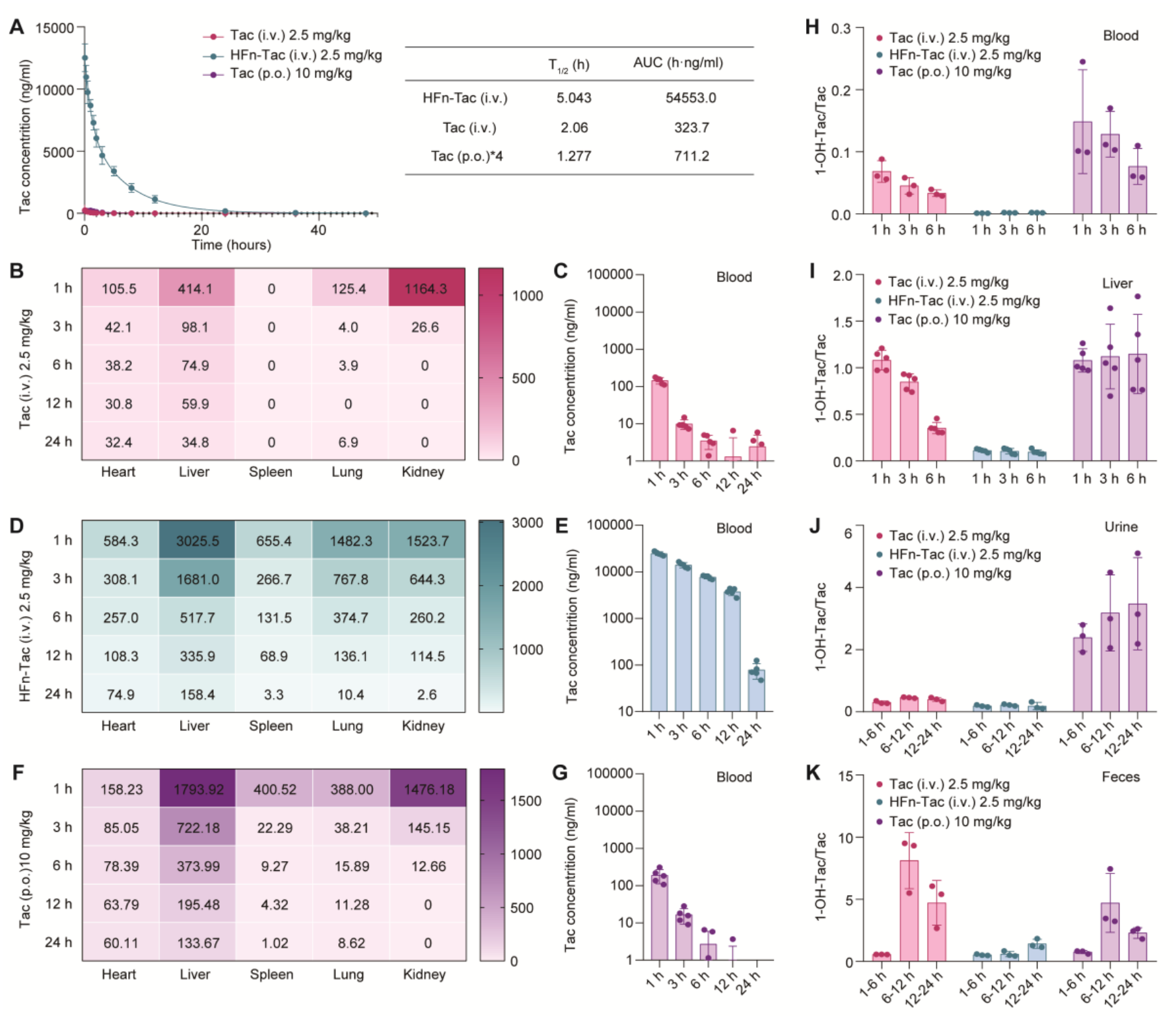
Pharmacokinetics, tissue distribution, and metabolic profiling of free and ferritin-encapsulated tacrine. (**A**) Blood concentration-time profiles of tacrine in rats after administration of free Tac intravenously (i.v.), HFn-Tac intravenously (i.v.), or free Tac orally (p.o.), with curves fitted using a two-compartment model (n = 5). (**B–G**) Tissue and blood distribution of Tac in mice after the indicated treatments (n = 5). **B,C**, free Tac (i.v., 2.5 mg kg^−1^); **D,E**, HFn-Tac (i.v., 2.5 mg kg^−1^); **F,G**, free Tac (p.o., 10 mg kg^−1^). (**H–K**) Tac-OH/Tac ratios in different biological compartments, where Tac-OH denotes the measured CYP450-associated metabolite 1-hydroxy-tacrine: **H**, blood (n = 3); **I**, liver (n = 5); **J**, urine (n = 3); **K**, feces (n = 3).

### 2.2 Ferritin encapsulation reduces measurable metabolic conversion of tacrine

To investigate the mechanism underlying the reduced hepatotoxicity observed with HFn-encapsulated tacrine, we performed pharmacokinetic, tissue-distribution, and metabolic profiling. For serial blood pharmacokinetic sampling, rats were administered HFn-Tac or free Tac intravenously at the same Tac-equivalent dose, while a higher oral dose of free Tac was included as a clinically relevant reference to account for limited gastrointestinal absorption. Compared with intravenous free Tac, intravenous HFn-Tac increased the apparent plasma half-life from 2.06 to 5.04 h and increased the AUC of measured plasma Tac from 323.7 to 54,553.0 ng·h mL^−1^ (168.5-fold; Fig. 3A). This pharmacokinetic profile demonstrates that HFn encapsulation markedly prolongs systemic circulation and enhances Tac exposure.

Tissue-distribution analysis in mice revealed higher absolute Tac levels in the liver after intravenous HFn-Tac administration than after intravenous free Tac administration, likely reflecting its prolonged half-life and increased systemic exposure (Figs. 3B–G). However, the liver-to-blood ratio of Tac was lower in the HFn-Tac group (Supplementary Fig. 4), suggesting reduced hepatic partitioning relative to circulating Tac levels. Orally administered free Tac also showed notable liver accumulation, consistent with first-pass hepatic exposure after gastrointestinal absorption[25].

Tacrine exerts its therapeutic activity mainly in its parent form, whereas its hepatotoxicity has been associated with CYP450-mediated metabolism. We quantified 1-hydroxy-tacrine (1-OH-Tac; Tac-OH), a representative CYP450-associated phase I metabolite, as an indicator of Tac metabolic conversion[26]. The HFn-Tac (i.v.) group produced the lowest Tac-OH/Tac ratios in both blood (Fig. 3H) and liver (Fig. 3I), despite hepatic Tac levels comparable to those in the Tac (p.o.) group (Supplementary Figs. 5A–C). By contrast, the free Tac (i.v.) and Tac (p.o.) groups produced similarly elevated hepatic Tac-OH/Tac ratios, indicating extensive metabolism of unencapsulated Tac regardless of administration route. Tac-OH levels in urine (Fig. 3J) and feces (Fig. 3K) were also significantly lower in the HFn-Tac group, further supporting reduced CYP450-associated metabolic conversion of Tac.

Most intravenous free Tac was cleared within 6 h, whereas HFn-Tac showed sustained excretion of unmetabolized Tac from 6 to 12 h (Supplementary Figs. 5D,E). Comparable total urinary excretion at 24 h indicated delayed rather than prevented elimination after HFn encapsulation (Supplementary Figs. 5D–F). Fecal excretion similarly showed delayed Tac clearance (Supplementary Figs. 5G–I). Substantial unmetabolized Tac in feces after oral dosing was consistent with incomplete gastrointestinal absorption.

Together, these findings indicate that HFn encapsulation prolongs systemic circulation and increases systemic and hepatic Tac exposure, while reducing measurable CYP450-associated metabolic conversion. This dissociation suggests that the reduced hepatotoxicity of HFn-Tac is shaped by altered intrahepatic drug fate rather than by reduced total hepatic exposure.

### 2.3 Kupffer cell sequestration of HFn-Tac limits hepatocyte exposure

Despite increased hepatic Tac exposure, HFn-Tac markedly reduced tacrine-induced hepatotoxicity, suggesting that ferritin encapsulation alters the intrahepatic fate of its payload. To test this possibility, we analyzed the spatiotemporal localization of Cy5.5-labelled HFn after intravenous injection. Within 1 h, HFn fluorescence was predominantly localized along hepatic sinusoids (Supplementary Fig. 6A and Figs. 4A–C, Videos 1 and 2). Over time, the sinusoidal fluorescence signal declined, accompanied by progressive enrichment in Kupffer cells (Figs. 4D–F). Flow cytometry further showed significantly greater Cy5.5-HFn uptake by Kupffer cells than by hepatocytes in vivo (Figs. 4G–I). Consistently, in vitro co-culture assays showed preferential internalization of FITC-labelled HFn by RAW264.7 macrophages over Hepa1-6 hepatocytes in this matched murine system (Supplementary Figs. 6B,C).

**Figure 4.**
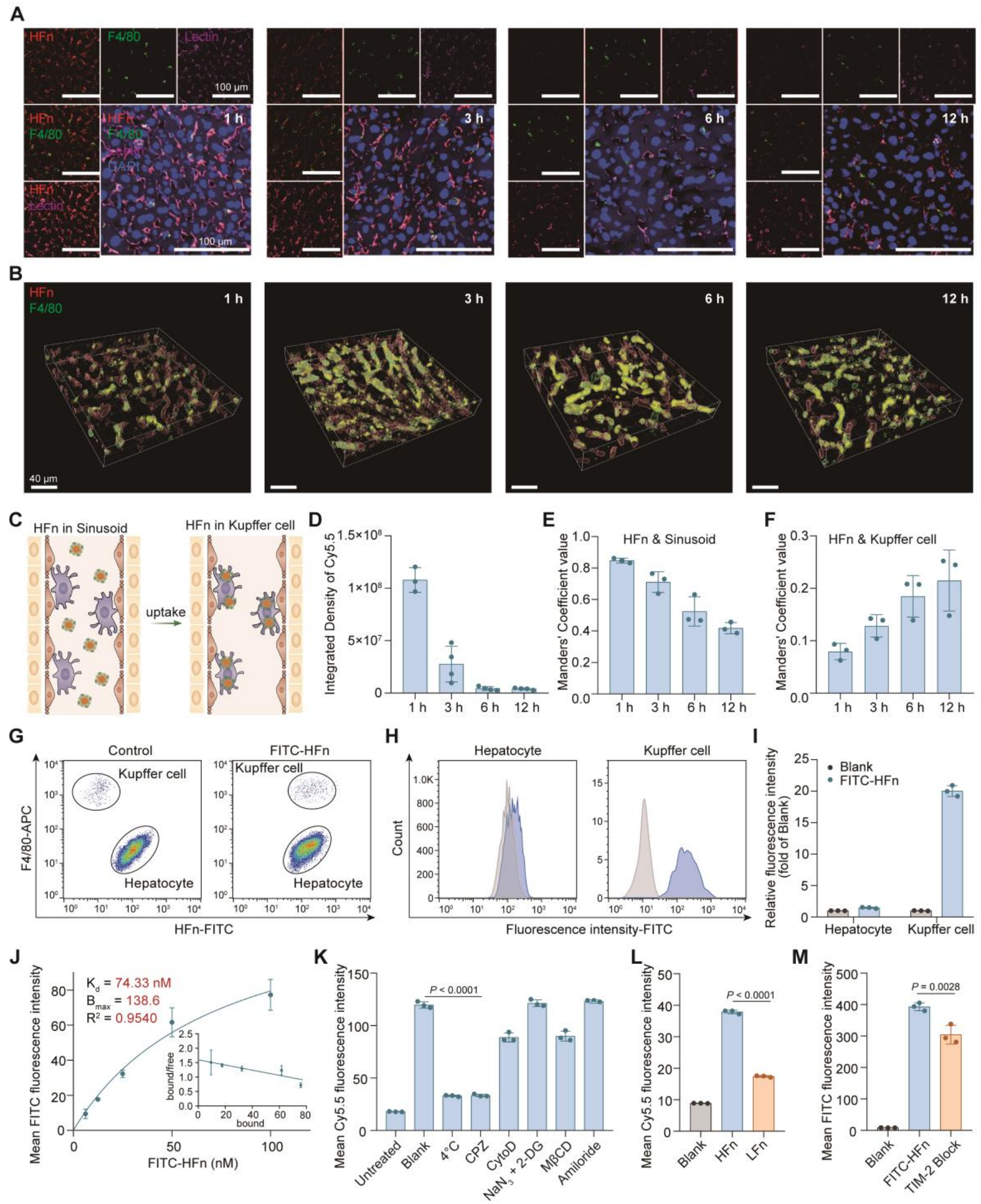
Intrahepatic trafficking and Kupffer cell uptake of HFn. (**A**) Immunofluorescence analysis of Cy5.5-labeled HFn in liver tissue at the indicated time points after intravenous injection. Red, HFn (Cy5.5); green, Kupffer cells (F4/80); magenta, hepatic sinusoids (lectin); blue, nuclei (DAPI). Scale bar, 100 µm. (**B**) Three-dimensional distribution of ferritin in the liver and its colocalization with Kupffer cells. Red, HFn (Cy5.5); green, Kupffer cells (F4/80); yellow, HFn and Kupffer cell colocalization. Scale bar, 40 µm. (**C**) Schematic diagram of HFn trafficking in the liver. (**D**) Time-dependent quantification of HFn fluorescence in liver tissue. (**E**) Colocalization of HFn with hepatic sinusoids over time. (**F**) Colocalization of HFn with Kupffer cells over time. (**G–I**) Flow-cytometric analysis and quantification of HFn uptake by hepatocytes and Kupffer cells isolated from mouse liver. (**J**) Saturation binding analysis of HFn to Kupffer cells (n = 3). (**K**) HFn uptake by Kupffer cells after treatment with different endocytosis-pathway inhibitors (n = 3). (**L**) Comparative uptake of HFn and LFn by Kupffer cells (n = 3). (**M**) Effect of Tim-2 blockade on HFn uptake by Kupffer cells (n = 3). P values were calculated using one-way ANOVA with Tukey’s posttests (**K–M**).

We next investigated the mechanism underlying HFn uptake by Kupffer cells. Saturation binding analysis in immortalized murine Kupffer cells (ImKC) revealed a dissociation constant (*K*_d_) of 74.33 nM, indicating a high-affinity interaction between HFn and ImKC cells (Fig. 4J). Cy5.5-HFn internalization by ImKC cells was markedly reduced by chlorpromazine treatment and low-temperature incubation at 4 °C, implicating energy-dependent, clathrin-associated endocytosis as a major uptake pathway, which means receptor-mediated uptake is the main pathway (Fig. 4K)[27]. ImKC cells internalized significantly more HFn than human light-chain ferritin (LFn), suggesting preferential uptake of HFn over LFn (Fig. 4L). Previous studies have implicated Tim-2 as a key receptor for HFn uptake in murine systems[28, 29]. Consistently, antibody-mediated blockade of Tim-2 significantly impaired HFn internalization in ImKC cells (Fig. 4M), supporting a Tim-2-dependent uptake process in the mouse experimental system.

Because HFn was preferentially internalized by Kupffer cells, we examined the intracellular fate of HFn-Tac in ImKC cells and assessed whether this uptake altered macrophage polarization. After receptor-associated uptake, HFn progressively colocalized with lysosomes, consistent with lysosomal routing of the protein cage (Supplementary Figs. 7A–C). Drug-release analysis showed a gradual decrease in intracellular Tac accompanied by a corresponding increase in extracellular Tac in the culture medium, indicating Tac could be released completely after Kupffer cell uptake (Supplementary Figs. 7D-E). Under matched treatment conditions, Kupffer cells generated substantially lower levels of Tac-OH than hepatocytes, indicating that Kupffer cell sequestration places tacrine in a cellular compartment with lower CYP450-associated metabolic capacity (Supplementary Fig. 7F). No statistically supported change in CD86, CD206, or the CD86/CD206 ratio was detected after HFn-Tac treatment under the tested conditions (Supplementary Figs. 7G–I). These results suggest that Kupffer cells can sequester HFn-Tac and gradually release Tac without triggering substantial macrophage activation under the tested conditions.

To investigate the functional relevance of Kupffer cell uptake in vivo, we depleted hepatic macrophages using clodronate liposomes (Supplementary Fig. 8A)[30]. Clodronate treatment efficiently reduced Kupffer cell abundance and did not significantly increase serum ALT when administered alone within the experimental window, indicating that the depletion protocol alone did not cause detectable acute hepatocellular injury. In Kupffer cell-depleted mice, HFn-Tac administration resulted in significantly higher serum ALT levels than in non-depleted controls, whereas free Tac treatment showed no comparable depletion-dependent change (Supplementary Figs. 8B,C). Kupffer cell depletion increased HFn accumulation in hepatocytes (Supplementary Fig. 8D) and also elevated levels of the CYP450-associated metabolite Tac-OH in both liver and plasma (Supplementary Figs. 8E–G). These data suggest that Kupffer cell sequestration of HFn-Tac limits hepatocyte exposure, reduces CYP450-associated tacrine metabolism, and contributes to its reduced hepatotoxicity.

### 2.4 Lysosomal routing of HFn-Tac in hepatocytes reduces CYP450-associated metabolism

Although HFn-Tac was predominantly sequestered by Kupffer cells in the liver, a small fraction reached the hepatic parenchyma and was internalized by hepatocytes (Figs. 4G–I). To assess the hepatocyte-level consequences of this residual exposure, we evaluated the effects of HFn-Tac in HepG2 cells. Compared with free Tac, HFn-Tac showed reduced cytotoxicity, with an increased IC_50_ value of 577.4 µM versus 386.1 µM for free Tac (Fig. 5A). Consistently, the proportion of apoptotic cells was lower in the HFn-Tac group (Figs. 5B–C), accompanied by reduced cleaved caspase-3 expression (Supplementary Fig. 9).

**Figure 5.**
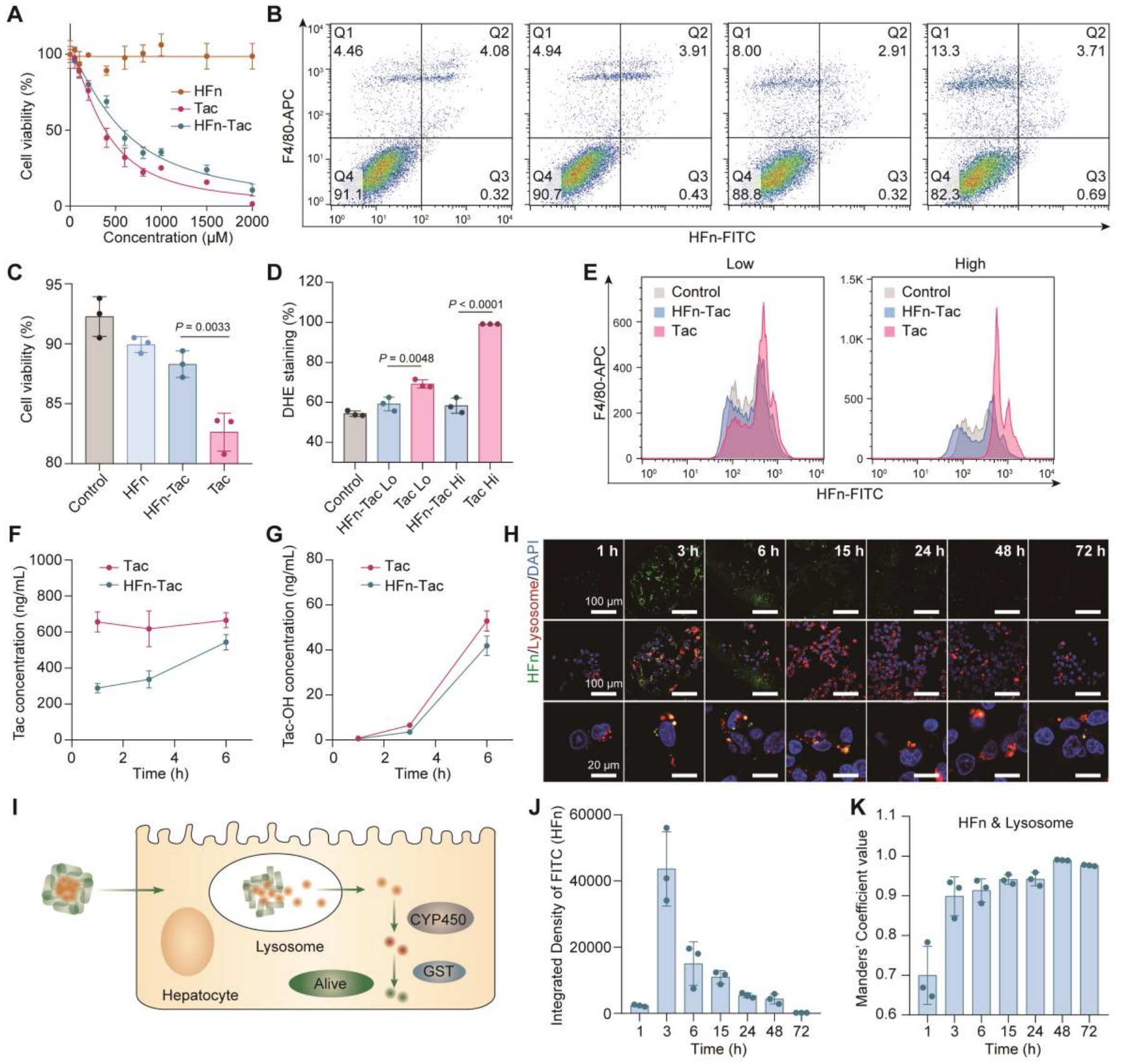
Reduced hepatocyte toxicity and lysosomal routing of HFn-Tac. (**A**) CCK-8 assay of HepG2 cell viability after treatment with free Tac or HFn-Tac (n = 3). (**B–C**) Annexin V/PI-based flow cytometry and quantification of viable cells in HepG2 cells after treatment with free Tac or HFn-Tac (n = 3). (**D–E**) DHE staining and quantification of DHE-derived fluorescence in HepG2 cells (n = 3). (**F–G**) Intracellular Tac and Tac-OH levels in hepatocytes after treatment with free Tac or HFn-Tac (n = 3). (**H**) Time-course imaging of HFn localization in hepatocytes. Green, HFn (FITC); red, lysosomes (LysoTracker); blue, nuclei (DAPI). Scale bars, 100 µm and 20 µm. (**I**) Schematic illustration of HFn uptake and lysosomal routing in hepatocytes. (**J**) Time-dependent quantification of intracellular HFn in hepatocytes. (**K**) Colocalization of HFn with lysosomes in hepatocytes over time. P values were calculated using one-way ANOVA with Tukey’s posttests (**C–D**).

Tacrine-related hepatotoxicity has been linked to CYP450-associated metabolism and downstream oxidative injury. Using DHE as a fluorescent oxidation probe, we detected concentration-dependent increases in DHE-derived red fluorescence after free Tac treatment, consistent with increased oxidative stress; this signal was attenuated by HFn-Tac (Figs. 5D,E and Supplementary Fig. 10). Lipid peroxidation in HepG2 cells also increased in a concentration- and time-dependent manner after free Tac treatment, but was reduced in the HFn-Tac group across most tested conditions (Supplementary Fig. 11A). Moreover, mitochondrial damage was notably lower in the HFn-Tac group than in the free Tac group (Supplementary Fig. 11B).

To elucidate the mechanism underlying this reduction in hepatocyte injury, we examined intracellular drug uptake and metabolism in HepG2 cells. Encapsulation within HFn slowed the intracellular appearance of Tac and limited intracellular accumulation of Tac-OH (Figs. 5F–G). Time-course imaging revealed gradual internalization of HFn, with peak uptake at approximately 3 h, followed by increasing colocalization with lysosomes (Figs. 5H–K)[31]. HFn remained detectable within lysosomes for up to 72 h, suggesting prolonged lysosomal routing of the protein cage. HFn uptake did not reduce LysoTracker fluorescence, consistent with maintained lysosomal acidification during the tested interval (Supplementary Fig. 12). These findings suggest that lysosomal routing of HFn-Tac delays the cytosolic availability of released tacrine in hepatocytes. By limiting rapid access of tacrine to CYP450-associated metabolic processes, this routing reduces measurable Tac-OH formation and attenuates downstream oxidative injury, thereby limiting tacrine-induced hepatocyte damage.

### 2.5 Extension of the intrahepatic trafficking principle to other hepatotoxic payloads

To examine whether the hepatoprotective effect could extend beyond tacrine to another compatible HFn-loaded hepatotoxic drug, we evaluated HFn-encapsulated epirubicin (HFn-Epi). Compared with free Epi, HFn-Epi reduced mortality in mice following intravenous administration at 30 mg kg^−1^ (Supplementary Fig. 13A). Serum ALT and AST levels were also markedly lower in the HFn-Epi group, indicating attenuated liver injury (Supplementary Figs. 13B–C). In cellular assays, HFn-Epi exhibited reduced hepatotoxicity compared with free Epi, and the difference diminished over time, supporting a shared mechanism based on slowed cellular uptake and delayed release (Supplementary Figs. 13D-H). Kupffer cell depletion weakened the protective effect of HFn-Epi, further supporting the contribution of Kupffer cell sequestration to HFn-mediated hepatoprotection (Supplementary Fig. 13I).

To place this principle in a broader nanomedicine context, we also compared free doxorubicin (Dox), HFn-Dox, and Doxil, a clinically used PEGylated liposomal doxorubicin formulation. Using the intrinsic fluorescence of Dox for flow-cytometric analysis, we found that nanoformulated Dox showed increased association with Kupffer cells and reduced distribution in hepatocytes compared with free Dox (Supplementary Figs. 14A–B). The Doxil group showed particularly low hepatocyte-associated distribution, possibly because its larger particle size limits penetration into the hepatic parenchyma. Consistently, nanoformulated Dox showed reduced liver injury compared with free Dox, whereas Kupffer cell depletion increased toxicity (Supplementary Figs. 14C–E). Together, the HFn-Epi and Dox results extend the intrahepatic spatial-trafficking principle beyond Tac and demonstrate that nanocarrier-dependent cellular distribution is an important determinant of payload-associated hepatotoxicity.

### 2.6 Safety profile of HFn-Tac

We evaluated the safety of repeated HFn-Tac administration. Histological analysis of major organs showed no treatment-associated abnormalities outside the liver, and body weight remained stable during treatment (Supplementary Fig. 15). The tested non-hepatic serum biochemical indicators showed no marked HFn-Tac-associated changes, whereas free Tac altered renal-related markers, including UA and CREA, consistent with greater systemic toxicity and renal elimination burden (Supplementary Fig. 16).

Because protein-based nanocarriers may raise immunogenicity concerns, we evaluated immune responses after repeated administration twice weekly for five weeks. HFn-Tac did not significantly increase hepatic TNF-α, IL-6, or IL-1β levels, indicating that repeated administration did not induce detectable immune-mediated liver inflammation under the tested conditions. However, inflammatory cytokine levels were increased in the HFn-only group (Supplementary Figs. 17A–C). To further assess carrier-specific humoral responses, we measured anti-HFn antibodies in blood. Anti-HFn antibody levels were minimal after one week. At week five, an anti-HFn antibody signal was detected in the HFn-only group but not in the HFn-Tac group (Supplementary Figs. 17D–E). One possible explanation is that the heat-based loading process used to prepare HFn-Tac may reduce certain antigenic features of the carrier, as supported by the reduced antibody response to heat-treated HFn, but this possibility requires further mechanistic investigation (Supplementary Fig. 17F).

### 2.7 HFn-Tac enhances brain delivery and cholinergic pharmacodynamics in AD-related models

We next evaluated the brain delivery and cholinergic pharmacodynamic effects of HFn-Tac in vitro and in vivo. In PC12 cells, HFn-Tac inhibited AChE activity to a degree comparable to free Tac, indicating that ferritin encapsulation preserved the cholinergic activity of tacrine (Fig. 6A). In an in vitro blood-brain barrier (BBB) Transwell model, FITC-HFn showed efficient time-dependent transport across the endothelial monolayer compared with FITC-LFn (Fig. 6B, Supplementary Fig. 18). Consistently, intravenous HFn-Tac produced higher and more sustained brain Tac exposure than free Tac, supporting the contribution of prolonged circulation and HFn-mediated brain delivery (Fig. 6C). Moreover, HFn-Tac treatment resulted in stronger inhibition of AChE activity in brain tissue (Fig. 6D).

**Figure 6.**
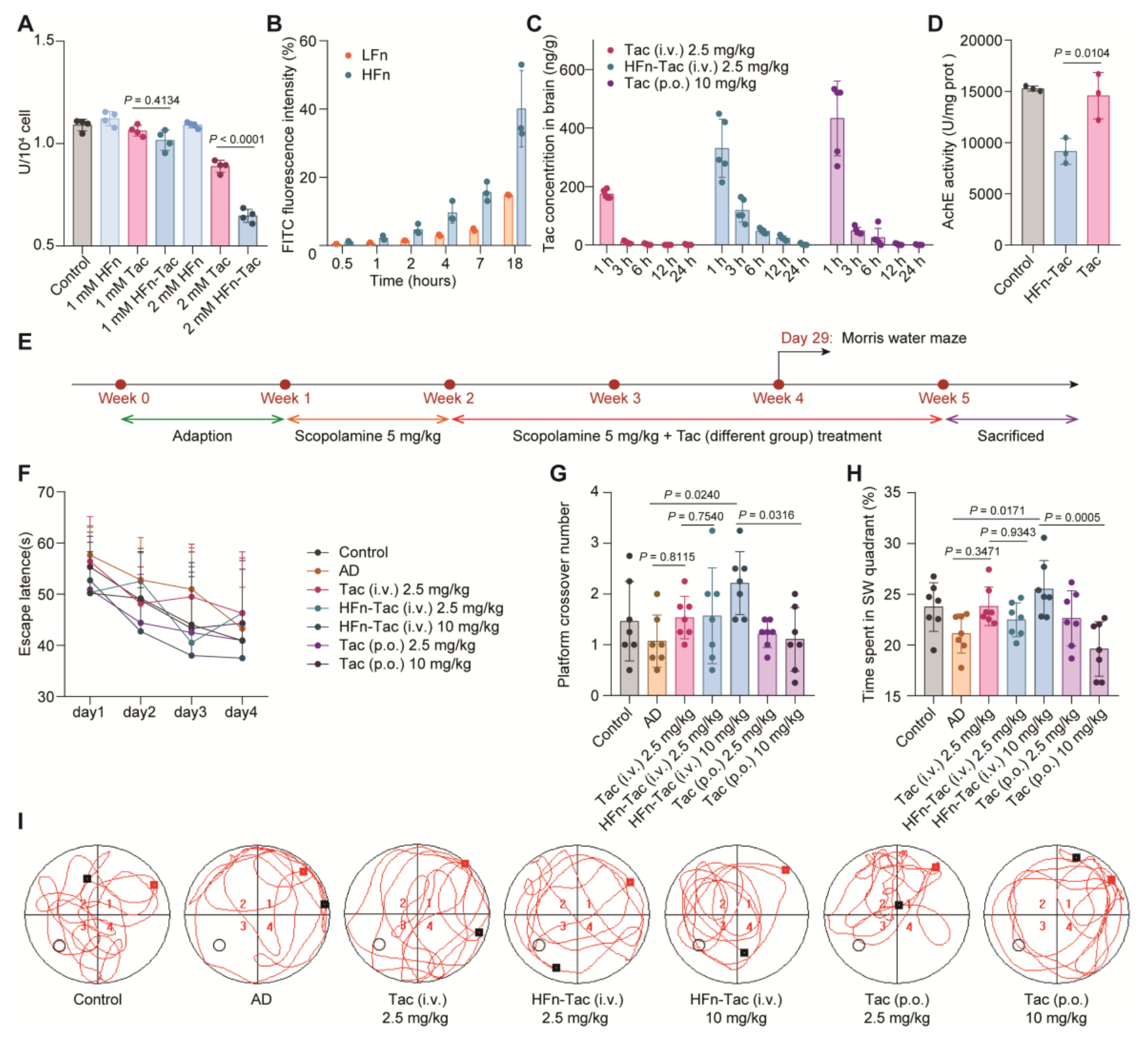
HFn-Tac enhances brain tacrine exposure and cholinergic efficacy in a scopolamine-induced cholinergic-deficit model. (**A**) Inhibition of cellular AChE activity by free Tac and HFn-Tac (n = 4). (**B**) Comparative Transwell transport of HFn and LFn across an in vitro blood–brain barrier model (n = 3). (**C**) Brain Tac exposure in mice after administration of free Tac or HFn-Tac (n = 5). (**D**) Inhibition of AChE activity in mouse brain tissue 3 h after administration of free Tac or HFn-Tac (n = 3). (**E–I**) Behavioral assessment in the scopolamine-induced cholinergic-deficit mouse model (n = 7). **E**, Experimental design. **F**, Escape latency to find the hidden platform during Morris water maze training. **G**, Number of platform crossings in the probe trial. **H**, Percentage of time spent in the target quadrant. **I**, Representative swimming paths in the probe trial. P values were calculated using one-way ANOVA with Tukey’s posttests (**A**, **D**, **G–H**).

We assessed cognitive performance in a scopolamine-induced cholinergic-deficit model (Fig. 6E)[32]. Intravenous HFn-Tac tended to shorten hidden-platform escape latency relative to intravenous free Tac and improved probe-trial readouts, including platform crossings and time in the target quadrant (Figs. 6F–I). In APP/PS1 mice, HFn-Tac did not alter visible-platform latency or swimming speed, indicating preserved motor function (Supplementary Figs. 19C,D). HFn-Tac reduced hidden-platform latency on the final training day, whereas probe-trial and novel-object-recognition readouts showed favourable trends that did not consistently reach statistical significance (Figs. 7A–F and Supplementary Figs. 19B,E). Thus, HFn-Tac preserved tacrine pharmacology, increased brain exposure and improved behaviour in the scopolamine model; the APP/PS1 data provide supportive, rather than disease-modifying, evidence of functional benefit.

**Figure 7.**
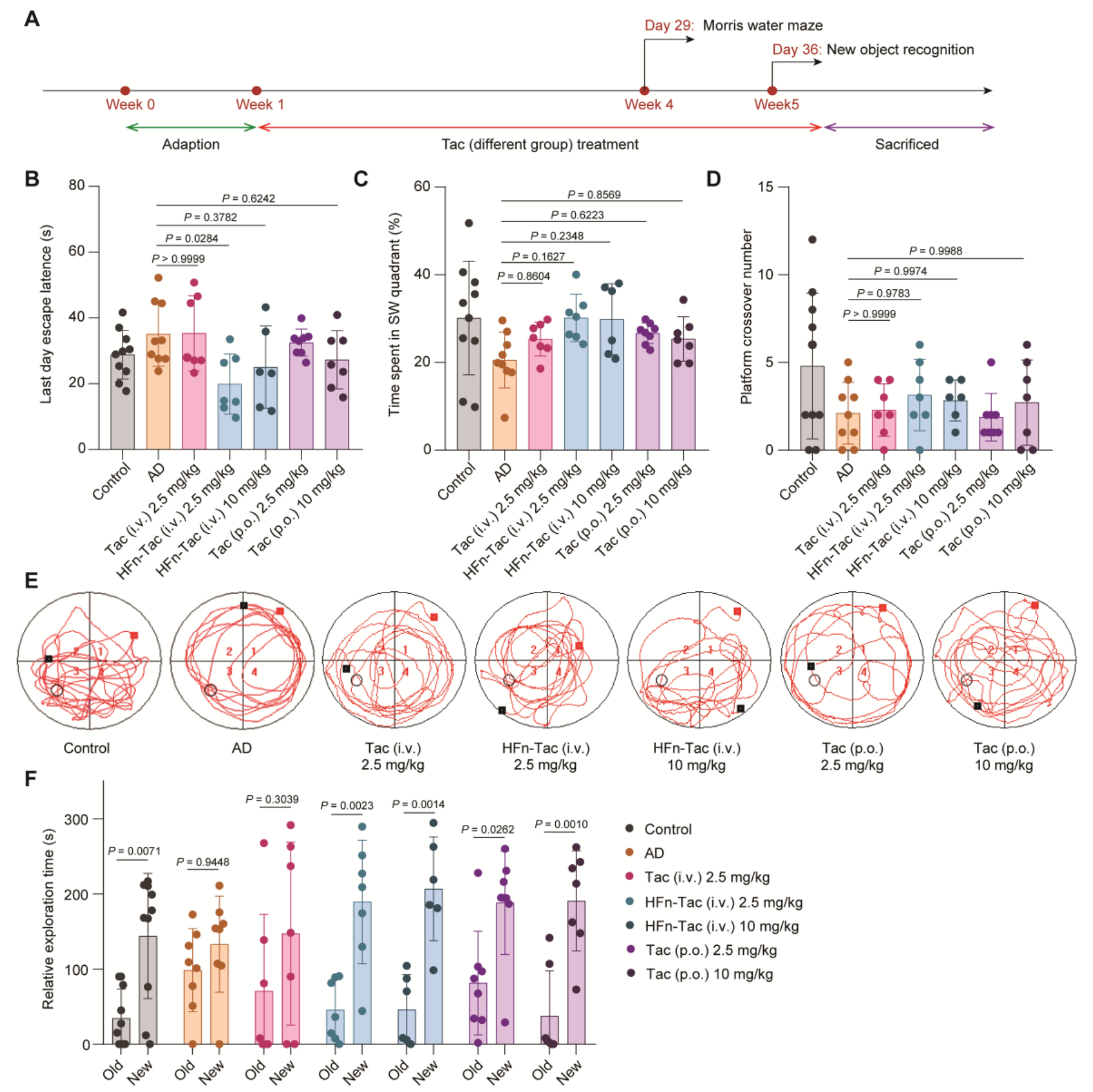
Behavioral assessment of HFn-Tac in APP/PS1 amyloid-pathology mice. (**A**) Experimental design. Groups: Control (n = 10), APP/PS1 (n = 9), Tac (i.v., 2.5 mg kg^−1^, n = 7), HFn-Tac (i.v., 2.5 mg kg^−1^, n = 7), HFn-Tac (i.v., 10 mg kg^−1^, n = 6), Tac (p.o., 2.5 mg kg^−1^, n = 8), and Tac (p.o., 10 mg kg^−1^, n = 7). (**B**) Escape latency on the final day of the hidden platform test in the Morris water maze. (**C**) Percentage of time spent in the target quadrant during the probe trial. (**D**) Number of platform crossings during the probe trial. (**E**) Representative swimming paths during the probe trial. **(F)** Time spent exploring novel and familiar objects in the novel object recognition test. P values were calculated using one-way ANOVA with Tukey’s posttests (**B–D, F**).

## 3. Conclusion and Discussion

This study identifies intrahepatic spatial segregation as a key determinant of nanocarrier-associated drug metabolism and hepatotoxicity. Although hepatic accumulation is often considered a liability for intravenously administered nanomedicines, our findings show that total liver exposure alone does not determine toxicological outcome. HFn-Tac increased systemic and hepatic Tac exposure relative to free tacrine, yet produced markedly lower liver injury in both acute and repeated-dose settings. This apparent dissociation was explained by altered intrahepatic trafficking, in which ferritin encapsulation redirected tacrine away from rapid hepatocyte metabolic access and toward cellular and subcellular compartments associated with reduced CYP450-associated metabolic conversion.

Sinusoid and Kupffer cells played a central role in this process. Fluorescence tracking showed that HFn was isolated from entering liver parenchyma by Sinusoids and then preferentially taken up by Kupffer cells rather than hepatocytes. Kupffer cell depletion redistributed HFn toward hepatocytes, increased 1-OH-Tac formation, and exacerbated liver injury, demonstrating that Kupffer cell sequestration is a key protective component of HFn-Tac-mediated spatial regulation. Because hepatocytes are the principal site of CYP450-mediated xenobiotic metabolism, shifting HFn-Tac toward Kupffer cells reduces payload access to the metabolic machinery most closely linked to tacrine hepatotoxicity. Consistently, Kupffer cells generated substantially lower levels of Tac-OH than hepatocytes under matched treatment conditions.

HFn-Tac also exhibited subcellular segregation within hepatocytes. The fraction of HFn-Tac that entered hepatocytes was routed to lysosomes, where the ferritin cage remained detectable for extended periods. This lysosomal routing delayed the cytosolic availability of released tacrine, reduced measurable Tac-OH formation, and attenuated downstream oxidative stress, lipid peroxidation, mitochondrial damage, and apoptosis. These results suggest that intracellular trafficking can regulate not only delivery efficiency but also metabolic accessibility. For drugs whose toxicity depends on CYP450-associated metabolism, limiting rapid access to hepatocyte metabolic compartments may provide an additional layer of protection.

These findings complement strategies aimed at reducing hepatic uptake of nanomedicines. Hepatic capture remains common, even after circulation-prolonging surface modification. Our results indicate that hepatic uptake is not uniformly harmful; toxicity depends on the liver cell types and subcellular compartments receiving the payload. This shifts nanocarrier design from organ-level biodistribution towards spatial control of tissue drug metabolism. The HFn-epirubicin and doxorubicin data support broader relevance, although protection will depend on carrier size, surface properties, receptor engagement, formulation stability, release kinetics and payload metabolism. Accordingly, the balance among parent-drug toxicity, metabolite-mediated toxicity and metabolite activity provides a rational payload-selection criterion: the approach is most directly suited to compounds for which limiting rapid hepatocyte access is expected to improve the therapeutic index while retaining parent-drug activity.

Several translational considerations remain. The spatial-trafficking mechanism was established in mouse liver and murine Kupffer-cell systems. Ferritin-receptor usage is species-dependent: Tim-2 contributes to HFn uptake in mice, whereas TfR1 is an established HFn receptor in human cells, and HFn-Tac retained TfR1-binding activity after drug loading. These findings support receptor-facilitated HFn uptake as a conserved functional principle, while motivating quantitative validation across human liver macrophages and hepatocytes in human-relevant models. Long-term safety also requires further evaluation, particularly because protein-based nanocarriers can raise immunogenicity concerns. Although repeated HFn-Tac administration did not induce detectable immune-mediated liver inflammation under the tested conditions, the carrier-specific immune response observed in the HFn-only group indicates that immunological effects should be carefully assessed in future studies. Tac-OH provided a measurable indicator of CYP450-associated tacrine metabolism; future profiling can extend this analysis to reactive intermediates.

From a clinical perspective, this work provides a framework for improving the safety of hepatotoxic drugs. Clinically used AChE inhibitors for AD include donepezil, rivastigmine and galantamine[33–35]. Tacrine was withdrawn or severely restricted because of hepatotoxicity, but tacrine-like agents remain pharmacologically interesting owing to BBB permeability, dual AChE/BuChE inhibition and additional neuropharmacological activities[26, 36–41]. HFn encapsulation mitigated tacrine hepatotoxicity, improved pharmacokinetics, increased brain Tac exposure, improved behaviour in the scopolamine model and produced favourable trends in APP/PS1 mice. These findings support re-evaluation of tacrine-like cholinergic agents using delivery strategies designed to improve safety.

In summary, this work establishes intrahepatic spatial segregation of drug metabolism as a nanocarrier design principle. By shifting payload access away from hepatocyte metabolic machinery and toward hepatic clearance compartments, ferritin nanocarriers can reduce metabolism-associated hepatotoxicity while maintaining or enhancing therapeutic exposure.

## 4. Experimental Section

*Materials*: Reagents: Tacrine (A79922), FITC (F7250), bovine serum albumin (B2064), collagenase (C5138), phenacetin (77440), ethyl acetate (650528), and acetylcholinesterase (C3389) were purchased from Sigma-Aldrich (USA). The CCK-8 assay kit (CK04), JC-1 assay kit (MT09), and Annexin V assay kit (AD10) were purchased from DOJINDO (Japan). LysoTracker (L7528), HBSS (C14175500BT), BODIPY 581/591 C11 (D3861), and the BCA

Protein Assay Kit (23225) were purchased from Thermo Fisher (USA). The Micro Acetylcholinesterase (AChE) Assay Kit (BC2025), TMB Single-Component Substrate Solution (PR1200), antifade mounting medium (S2100), DAPI solution (C0065), NaHCO_3_ (S5240), Na_2_CO_3_ (S5180), Na_2_HPO_4_·12H_2_O (D9790), KH_2_PO_4_ (P7392), and NaCl (S8210) were purchased from Solarbio (China). TfR1 (11020-H07H) and anti-TfR1 (11020-MM02) were purchased from Sino Biological (China). NaOH (S817968) was purchased from Macklin (China). Tween 20 (0777), 4% PFA (P4500), and Tris (0497) were purchased from LABLEAD (China). DMSO (D3850) was purchased from Innochem (China). Anti-mouse IgG (NA931) was purchased from GE Healthcare (UK). Acetonitrile (A3889) and methanol (M6889) were purchased from HiPure Chem. 1-Hydroxy Tacrine (T-272) was purchased from TLC. Clodronate liposomes (40337) and control liposomes (40338) were purchased from Yeasen (China). Hoechst (E607328) was purchased from Sangon Biotech. Scopolamine hydrobromide trihydrate (S107418) and epirubicin hydrochloride (E122334) were purchased from Aladdin (China). DHE (BN11008) was purchased from Biorigin. OCT (C2077) was purchased from Sakura (Japan). Anti-F4/80 antibody (ab300421, 1:5000 dilution) and anti-ferritin heavy chain antibody (ab75972, 1:100 dilution) were purchased from Abcam. Lycopersicon esculentum (tomato) lectin (DL-1177-1, 1:50 dilution) was purchased from Vector. APC anti-mouse F4/80 antibody (E-AB-F0995E, 5 µL/test) was purchased from Elabscience. F4/80 (D4C8V) XP® Rabbit mAb (Alexa Fluor® 488 Conjugate) (27076, 1:50 dilution) and cleaved caspase-3 (Asp175) (5A1E) Rabbit mAb (9664S, 1:5000 dilution) were purchased from Cell Signaling Technology (USA). PerCP anti-mouse F4/80 antibody (123126, 1 µg per 10^6^ cells) was purchased from BioLegend. Tim-2 (sc-53770, 1 µg per 10^6^ cells) was purchased from Santa Cruz Biotechnology (Europe). β-Tubulin Mouse mAb (AC021, 1:5000 dilution) was purchased from ABclonal (China).

### Cells

The human hepatocellular carcinoma cell line HepG2 (HB-8065), rat pheochromocytoma cell line PC12 (CRL-1721), mouse endothelial cell line bEnd.3 (CRL-2299), mouse macrophage cell line RAW264.7 (TIB-71), and mouse hepatoma cell line Hepa1-6 (CRL-1830) were purchased from ATCC (USA). The mouse Kupffer cell line ImKC was purchased from BNCC (China). HepG2 cells were maintained in MEM supplemented with 10% FBS, 1% non-essential amino acids, 1% sodium pyruvate, and 1% penicillin-streptomycin. PC12 and ImKC cells were maintained in RPMI 1640 medium containing 10% FBS and 1% penicillin-streptomycin. RAW264.7, bEnd.3, and Hepa1-6 cells were maintained in DMEM containing 10% FBS and 1% penicillin-streptomycin. All cells were maintained at 37 °C in a humidified 5% CO_2_ atmosphere.

### Animals

Male 8-week-old ICR mice, BALB/c mice, C57BL/6J mice, and Sprague-Dawley rats were purchased from Beijing Huafukang Biotechnology (China). Male 12-month-old APP/PS1 transgenic mice were purchased from Genepax Biotechnology Co., Ltd. Mice were housed under constant environmental conditions (room temperature, 21 ±2 °C; relative humidity, 40– 70%; 12 h light/12 h dark cycle) with ad libitum access to food and water. All animal experiments were performed in compliance with relevant guidelines and were approved by the Committee on the Ethics of Animal Experiments of the Institute of Biophysics, Chinese Academy of Sciences (approval number: SYXK202215).

### Determination of animal tolerance

Eight-week-old male BALB/c mice were administered HFn-Tac or free Tac by tail-vein injection at the indicated dose levels. Dose-escalation experiments were performed to determine the operational LD_0_ and median lethal dose (LD_50_) of each formulation. Mouse mortality was recorded within 24 h after administration at each dose level (n = 5 per dose group). Operational LD_0_ and LD_50_ values were determined from the 24-h mortality data using GraphPad Prism 8.0.

#### Animal safety assessment

For single-dose safety evaluation, eight-week-old male ICR mice were assigned to different treatment groups and administered free Tac intravenously, HFn-Tac intravenously, or free Tac orally at the indicated Tac-equivalent doses (2.5 or 10 mg kg^−1^; n = 5 per group). Blood samples were collected at 6, 12, 24, and 48 h after administration, and serum ALT and AST levels were measured to evaluate liver injury.

For repeated-dose safety evaluation, eight-week-old male ICR mice received the indicated treatments once daily for 28 consecutive days (n = 6 per group). Body weight was recorded weekly. On day 29, blood samples were collected to assess serum ALT and AST levels. Mice were then euthanized, and the heart, liver, spleen, lungs, kidneys, and brain were harvested for H&E staining and histopathological analysis.

### Animal pharmacokinetic study

Blood drug concentration measurement. After fasting for 12 h, male Sprague–Dawley rats received intravenous free Tac (2.5 mg kg^−1^), intravenous HFn-Tac (Tac-equivalent dose, 2.5 mg kg^−1^), or oral free Tac (10 mg kg^−1^; n = 5 per group). Blood samples were collected at 5, 15, 30, 45, 60, 90, 120, 180, 300, 480, 720, 1440, 2160, and 2880 minutes, and plasma was extracted. The sample preparation and mass spectrometry method followed previously reported protocols[42]. Briefly, a standard curve for Tac was prepared using blank plasma, with final sample concentrations of 1, 2, 5, 10, 20, 50, 100, 200, 500, 1000, 2000, 5000, and 10000 ng mL^−1^. For each sample/blank plasma, 40 µL was mixed with 10 µL of phenacetin as an internal standard (100,000 ng mL^−1^), followed by alkalization with 10 µL of 5 M sodium hydroxide. The sample was extracted with 0.5 mL of ethyl acetate, vortexed for 2 minutes, and centrifuged. The organic phase was transferred to a centrifuge tube and evaporated to dryness. The residue was reconstituted in 100 µL of mobile phase (8% acetonitrile + 0.1% formic acid), vortexed for 1 minute, and the supernatant was collected for UPLC-MS analysis. The final data were quantified based on the ratio of the peak areas of Tac to phenacetin. Tissue biodistribution analysis. After fasting for 12 h, male 8-week-old ICR mice received intravenous free Tac (2.5 mg kg^−1^), intravenous HFn-Tac (Tac-equivalent dose, 2.5 mg kg^−1^), or oral free Tac (10 mg kg^−1^; 25 mice per group). At 1, 3, 6, 12 and 24 h, five mice per group were euthanized and heart, liver, spleen, lung, kidney, brain and blood were collected. Tissues were diluted with saline (heart, spleen and lung, 1:2; kidney and brain, 1:1; liver, 1:10) and homogenized. Blank and test homogenates (25 µL) were processed as described for plasma.

Metabolite analysis. Blood and liver samples for metabolite analysis were collected using the same procedure as in the tissue distribution study. Feces and urine were collected at 0–6, 6–12, and 12–24 h after administration using the same dosing methods. Feces were homogenized in saline at 1 g mL^−1^, and urine was diluted 1:10 with saline. A standard curve was established using Tac-OH as a reference and the internal standard method. Samples were then processed as described above and analyzed accordingly.

All mass spectrometry analyses were performed using an UltiMate 3000 UHPLC system coupled to a TSQ Vantage triple quadrupole mass spectrometer (Thermo Fisher, USA). Chromatographic separations were performed on an ACQUITY UPLC BEH C18 column (1.7 µm, 50 ×2.1 mm i.d.; Waters, Milford, MA, USA).

### Kupffer cell targeting validation

For tissue imaging analysis, male 8-week-old ICR mice were injected intravenously with HFn-Cy5.5 (Cy5.5 dose: 2 nmol per mouse). Mice were sacrificed at 1, 3, 6, and 12 h after administration, and liver tissues were collected. Samples were fixed in 4% PFA, embedded in OCT, and sectioned using a Leica microtome (10 µm per slice for immunofluorescence analysis and 100 µm per slice for tissue clearing analysis). Samples were stained, cleared using a Norhai tissue clearing kit, and imaged with an Olympus FV3000 confocal microscope.

For flow cytometric analysis of in vivo HFn targeting to Kupffer cells, male 8-week-old ICR mice were injected intravenously with HFn-FITC (FITC dose: 5 nmol per mouse). Three hours after administration, mice were anesthetized, and hepatocytes and Kupffer cells were isolated in situ. Cells were stained with an F4/80 antibody and analyzed by flow cytometry to evaluate HFn targeting to Kupffer cells.

For the Kupffer cell depletion experiment, male 8-week-old ICR mice were intraperitoneally injected with clodronate liposomes to deplete macrophages[30]. After 24 h, mice were administered free Tac or HFn-Tac intravenously at a Tac-equivalent dose of 2.5 mg kg^−1^. Blood samples were collected at 1 and 3 h after administration (n = 3). At 3 h, mice were euthanized, and liver tissues were collected. Serum ALT levels and Tac and Tac-OH concentrations in blood and liver tissues were measured.

For verification of the Kupffer cell endocytosis pathway, ImKC cells were seeded at 1 ×10^6^ cells per well in 6-well plates. Cells were pre-incubated for 30 min with endocytosis inhibitors, including sodium azide (10 mM) plus 2-deoxyglucose (50 mM), chlorpromazine (10 µg mL^−1^), methyl-β-cyclodextrin (MBCD; 10 mM), amiloride (2.5 mM), cytochalasin D (10 µM), or incubated at 4 °C (n = 3). Cells were then incubated with HFn-Cy5.5 (HFn concentration, 0.5 mg mL^−1^) for 1 h. Uptake of Cy5.5-HFn was measured by flow cytometry. In parallel, ImKC cells were incubated with HFn-Cy5.5 or Cy5.5-LFn at the same protein concentration (0.5 mg mL^−1^), and uptake of the two ferritin forms was compared by flow cytometry.

For the cell binding assay, 100 µL of ImKC cell suspensions (2.5×10^6^ cells per milliliter) was incubated with FITC-conjugated HFn at concentrations ranging from 0 to 100 nM for 45 min at 4 °C in PBS containing 0.3% BSA. Unlabeled HFn at 40 µM was used as a competitor to determine nonspecific binding. After three washes with cold PBS, cells were analyzed immediately using a FACSCalibur flow cytometry system. The apparent *K*_d_ value was calculated by fitting the data using nonlinear regression in GraphPad Prism 8.0[43].

For receptor specificity analysis, ImKC cells were preincubated with mouse Tim-2 antibody at 10 µg mL^−1^ for receptor blockade and then incubated with FITC-conjugated HFn at 400 nM under the same conditions as described above. HFn binding or uptake was then analyzed by flow cytometry.

#### Cellular safety assessment

For the CCK-8 assay, HepG2 cells were seeded in 96-well plates at 1 × 10^4^ cells/well for 24 h. The medium was replaced with fresh medium containing Tac or HFn-Tac at varying concentrations (0, 50, 100, 200, 400, 600, 800, 1000, 1500, and 2000 µM; n = 3), and cells were incubated for 12 h. Cell viability was measured using a CCK-8 kit.

For apoptosis detection, HepG2 cells were seeded in 6-well plates at 2 × 10^5^ cells/well for 24 h. The medium was replaced with fresh medium containing HFn, Tac, or HFn-Tac (equivalent Tac concentration, 600 µM; n = 3). Cells were incubated for 12 h, and apoptosis was assessed using an Annexin V assay kit.

For oxidative-stress, lipid-peroxidation and mitochondrial-membrane-potential analyses, HepG2 cells were seeded in confocal dishes at 2 × 10^5^ cells per dish for 24 h and treated with Tac or HFn-Tac (Tac-equivalent concentrations, 200 or 500 µM). After 1, 3 or 12 h, cells were washed and stained with DHE, BODIPY 581/591 C11 or JC-1, respectively, and imaged using an Olympus FV3000 confocal microscope.

### Cellular uptake and intracellular localization

For cellular uptake analysis, HepG2 cells were seeded in 6-well plates at 2 × 10^5^ cells/well and incubated for 24 h. The medium was then replaced with fresh medium containing HFn, Tac, or HFn-Tac (equivalent Tac concentration, 50 µM; n = 3). At 1, 3, and 6 h after treatment, cells were digested, harvested, and washed with PBS. Intracellular concentrations of Tac and Tac-OH were measured using UHPLC-MS.

For intracellular localization of HFn, HepG2 cells were seeded in confocal dishes at 2 ×10^5^ cells/dish and incubated for 24 h. At defined time points (72, 48, 24, 16, 6, 3, and 1 h before the experiment), 40 µL of 52.1 µM HFn-FITC was added to each dish to achieve a final FITC concentration of 2 µM. For the 72, 48, 24, and 16 h time points, the medium was replaced 6 h before the corresponding endpoint to remove uninternalized HFn-FITC. Two hours before the end of incubation, 10 µL of 10 µM LysoTracker Red DND-99 lysosomal probe was added to each dish. Cells were incubated at 37 °C for the required duration of drug-cell interaction and then washed with PBS. Each dish was stained with 1 mL of 5 µg mL^−1^ Hoechst solution at room temperature for 10 min. Imaging was performed using an Olympus FV3000 confocal microscope.

### Co-culture of Hepa1-6 and RAW264.7 cells with FITC-HFn

Hepa1-6 and RAW264.7 cells were seeded in 12-well plates at 4 × 10^5^ cells per well. FITC-HFn was added at final FITC concentrations of 1 or 0.5 μM. After 1 h, cells were harvested, washed with PBS and stained with F4/80–APC at 4 °C for 30 min in the dark. Cells were washed and analysed immediately using a FACSCalibur flow cytometer.

### Localization of HFn in Kupffer cells

ImKC cells were seeded at a density of 2 ×10^5^ cells/dish in confocal culture dishes and incubated for 24 hours. At different time points (12, 6, 3, and 1 hour before the experiment), 40 μL of 52.1 μM FITC-HFn was added to each dish to ensure a final FITC concentration of 2 μM. (At the 12 and 6 hour time points, the medium was changed 3 hours before the corresponding time point to remove any uninternalized FITC-HFn). Two hours before the end of incubation, 10 µL of 10 μM LysoTracker® Red DND-99 lysosomal probe was added to each dish. Cells were incubated at 37 °C for the corresponding time and then washed with PBS. Each dish was stained with 1 mL of 5 μg mL^−1^ Hoechst solution at room temperature for 10 minutes. Imaging was performed using an FV3000 confocal microscope.

### Kupffer cell Tac release analysis

ImKC cells were seeded at a density of 2 ×10^5^ cells/well in 6-well plates and cultured for 24 hours. The medium was then replaced with fresh medium containing HFn-Tac (equivalent to a Tac concentration of 50 μM) (n = 3). After 6 hours of treatment, the medium was replaced again with fresh medium, and cells and supernatant were collected at 0, 0.5, 1, 3, 6, 12, 24, and 48 h after medium replacement, with fresh medium added as needed. The concentrations of Tac and Tac-OH in the cells and supernatant were determined using UHPLC-MS.

### Kupffer cell polarization verification

ImKC cells were seeded in 6-well plates at a density of 2 ×10^5^ cells per well and cultured for 24 h. The culture medium was then replaced with fresh medium containing free Tac or HFn-Tac at Tac-equivalent concentrations of 100 or 200 µM. After 48 h of incubation, cells were harvested, washed with PBS, and stained with antibodies against CD86 and CD206 at 4 °C for 30 min. Cells were then analyzed using a FACSCalibur flow cytometry system.

### Analysis of lysosomal status in HepG2 cells

HepG2 cells were seeded in 6-well plates at a density of 2 ×10^5^ cells per well and cultured for 24 h. To obtain different treatment durations, the medium was replaced with fresh medium containing free Tac or HFn-Tac at a Tac-equivalent concentration of 200 µM at 12, 6, or 3 h before analysis (n = 3). LysoTracker® Red DND-99 solution (10 µL, 10 µM) was added 2 h before the end of treatment to stain lysosomes. Cells were then harvested, washed with PBS, and immediately analyzed using a FACSCalibur flow cytometry system.

### Immunogenicity and systemic safety analysis

Eight-week-old male C57BL/6J mice were randomly assigned to different treatment groups and received PBS, intravenous free Tac at 2.5 mg kg^−1^, intravenous HFn-Tac at Tac-equivalent doses of 2.5 or 10 mg kg^−1^, intravenous HFn-only controls, or oral free Tac at 10 mg kg^−1^ (n = 5 per group). Treatments were administered twice weekly for 5 weeks. At the end of week 5, blood samples and liver tissues were collected. Serum anti-HFn antibody levels were measured to evaluate the immunogenic response to HFn-containing formulations. Serum biochemical parameters, including TP, BUN, CREA, UA, GLU, LDH, and CK, were measured to assess systemic safety. TNF-α, IL-6, and IL-1β levels in serum and liver tissue homogenates were also measured to evaluate systemic and hepatic inflammatory responses. In a separate comparison, mice received PBS or intravenous HFn-Tac, wild-type HFn or heat-treated HFn at the doses indicated in Supplementary Fig. 17F (n = 5 per group).

### Immunofluorescence staining

Tissue sections were fixed with 4% paraformaldehyde (PFA) for 10 min, followed by PBS washing. After blocking at room temperature for 1 h, the F4/80 antibody was diluted to 1:50 to stain Kupffer cells and incubated overnight at 4 °C. Following PBS washes, tomato lectin was diluted to 1:50 and used to stain blood vessels for 1 h at room temperature. After further PBS washes, a DAPI staining solution was applied to stain the nuclei for 15 min at room temperature. Finally, the slices were mounted using an anti-fade mounting medium.

### In situ isolation of hepatocytes and liver non-parenchymal cells

In situ hepatocyte isolation was performed as previously described with minor modifications[44]. Briefly, mice were anesthetized, and the liver was perfused in situ with prewarmed HBSS containing EDTA, followed by HBSS containing collagenase and CaCl_2_ at 37 °C, until the liver became pale and softened. The liver was then excised and gently dissociated to obtain a cell suspension, which was filtered through a 40 µm cell strainer. The cell suspension was centrifuged at 50 ×g for 2 min at 4 °C, and this washing step was repeated three times. Hepatocytes were collected from the pellet, whereas the supernatant containing non-parenchymal cells was retained for further analysis. Kupffer cells were identified or isolated from the non-parenchymal cell fraction using F4/80 as a marker.

### Transwell BBB permeability assay

bEnd.3 cells were seeded in the upper chambers of 24-well Transwell inserts at 2 × 10^5^ cells per well and cultured for 10 days to form a confluent monolayer. Barrier formation was verified by transendothelial electrical resistance, which exceeded 200 Ω·cm^2^ before transport measurements (Supplementary Fig. 18). FITC-labelled HFn or LFn was added to the upper chamber at 0.5 mg mL^−1^. Samples were collected from the lower chamber at 0.5, 1, 2, 4, 7 and 18 h and replaced with equal volumes of fresh medium.

Transported FITC-labelled protein was quantified using a fluorescence microplate reader. *Animal-based efficacy study*: Scopolamine-induced cholinergic-deficit behavioral experiment: Forty-nine 8-week-old male ICR mice were divided into 7 groups (n = 7). Before the experiment, mice were acclimated for 7 days. Six groups were intraperitoneally injected with scopolamine (5 mg kg^−1^) for 7 consecutive days to induce cholinergic dysfunction. The mice were then administered the following treatments: PBS control; scopolamine (i.p.) 5 mg kg^−1^; scopolamine + Tac (i.v.) 2.5 mg kg^−1^; scopolamine + HFn-Tac (i.v.) 2.5 mg kg^−1^; scopolamine + HFn-Tac (i.v.) 10 mg kg^−1^; scopolamine + Tac (p.o.) 2.5 mg kg^−1^; and scopolamine + Tac (p.o.) 10 mg kg^−1^. The treatments were administered for 21 consecutive days. Behavioral testing using the Morris water maze was performed 30 min after dosing according to the experimental schedule.

### APP/PS1 amyloid-pathology behavioural experiment

Forty-four 12-month-old male APP/PS1 mice were allocated to six treatment groups, and ten age-matched male C57BL/6J mice served as controls. Final group sizes were: control, n = 10; APP/PS1 plus PBS, n = 9; APP/PS1 plus intravenous Tac (2.5 mg kg^−1^), n = 7; APP/PS1 plus intravenous HFn-Tac (2.5 mg kg^−1^), n = 7; APP/PS1 plus intravenous HFn-Tac (10 mg kg^−1^), n = 6; APP/PS1 plus oral Tac (2.5 mg kg^−1^), n = 8; and APP/PS1 plus oral Tac (10 mg kg^−1^), n = 7. After 7 days of acclimation, treatments were administered for 30 days. The Morris water maze began on day 22 and novel object recognition was performed on day 29, each 30 min after dosing.

### Morris water maze test

The Morris water maze test was performed as previously described with minor modifications[45]. A circular pool with a diameter of 120 cm and a depth of 40 cm was used for the experiment. The pool was filled with water at 23 ±1°C and divided into four quadrants. On the first day, the visible platform test was conducted. Mice were placed in one of the quadrants, with the platform positioned above the water surface in a visible location. Each mouse was tested once in each of the four quadrants. The time taken to find the platform and the movement trajectory was recorded. When a mouse reached the platform, it was allowed to stay for 10 seconds. If a mouse failed to find the platform within 60 seconds, it was guided to the platform and allowed to stay for 10 seconds. On days 2–5, the hidden platform test was performed. The platform was placed 1 cm below the water’s surface, and the same procedure as the visible platform test was repeated. On the final day, the probe test was conducted. The platform was removed, and each mouse was placed in the first quadrant. Mice were given 120 seconds to search for the platform. The recording camera was connected to a digital tracking device, and the water-maze software was used to process the tracking information. The time it took for the mice to first pass the platform (escape latencies), platform crossover number, time spent in the target quadrant and the movement trajectory were collected and analyzed.

### Novel object recognition test

The novel object recognition test was performed as previously described with minor modifications[46]. A 50×50×50 cm open field and three objects (two identical and one novel) were prepared. Habituation Phase (Day 1): Each mouse was placed in the center of the open field, facing the wall closest to the experimenter, and allowed to explore the arena for 5 minutes. The time spent in the central area, the time spent in the peripheral area, the distance traveled, the movement speed, and the number of times the mouse crossed the central area were recorded. After exploration, the mouse was returned to its cage. To minimize olfactory interference, the open area was cleaned with 70% ethanol (v/v) between each trial. Familiarization Phase (Day 2): Two identical objects were placed in the open field, each positioned 5 cm from the wall. The mouse was placed in the field with its head facing away from the objects and allowed to explore for 10 minutes. The time spent exploring each object was recorded, and the mouse was then returned to its cage. Test Phase (1 hour after familiarization): One of the previously identical objects was replaced with a completely different novel object, positioned in the same location, 5 cm from the wall. The mouse was placed in the field with its head facing away from the objects and allowed to explore for 5 minutes. The time spent exploring each object was recorded, and the mouse was then returned to its cage.

### Statistical analysis

Statistical analyses were performed using GraphPad Prism 8.0. Sample sizes and statistical tests are specified in the figure legends. P values were two-sided unless otherwise stated, and P < 0.05 was considered statistically significant.

## Supporting information

Video Description

## Acknowledgements

The authors thank Prof. Jianping Jia’s group from the Innovation Center for Neurological Disorders, Department of Neurology, National Clinical Research Center for Geriatric Diseases, Xuanwu Hospital, Capital Medical University, for assistance with the construction of AD-related mouse models. This work was financially supported by the National Natural Science Foundation of China (Grant No. 81930050, X.Y.; 82122037, K.F.; 22121003, X.Y.; U23A20686, K.F.; 32301164, R.Z.), National Key Research and Development Program of China (No. 2021YFC2102900, K.F.; 2022YFA1205801, X.Y.), CAS Project for Young Scientists in Basic Research (YSBR-089, K.F.), and Key Laboratory of Biomacromolecules, Chinese Academy of Sciences (ZGD-2023-03, K.F.).

## Data Availability Statement

Data deposition. Atomic coordinates and structure factors have been deposited in the Protein Data Bank under accession code 9VCH (https://doi.org/10.2210/pdb9VCH/pdb). All data are available in the main text or the supplementary materials.

## Competing Interest Statement

The authors declare no competing interests.

## Funding

This work was financially supported by the National Natural Science Foundation of China (Grant No. 81930050, X.Y.; 82122037, K.F.; 22121003, X.Y.; U23A20686, K.F.; 32301164, R.Z.), National Key Research and Development Program of China (No. 2021YFC2102900, K.F.; 2022YFA1205801, X.Y.), CAS Project for Young Scientists in Basic Research (YSBR-089, K.F.), and Key Laboratory of Biomacromolecules, Chinese Academy of Sciences (ZGD-2023-03, K.F.).

## Supporting Information

Supporting Information is available from the author.

---

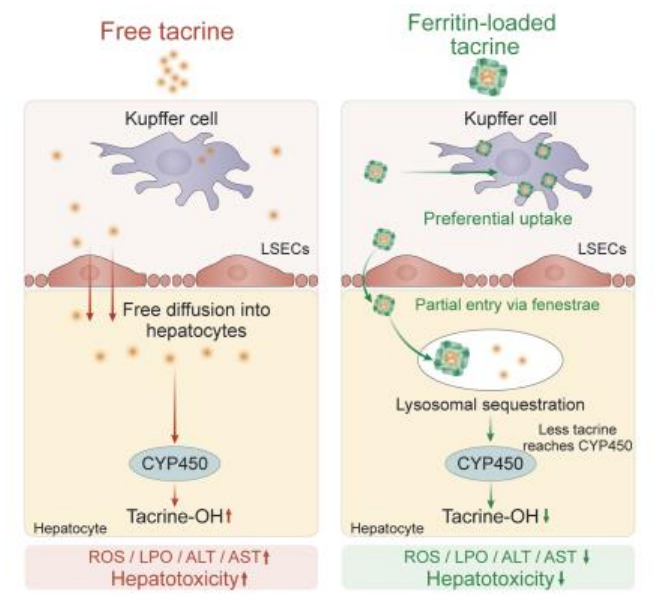
Table of Contents. Ferritin nanocarrier revives tacrine for Alzheimer’s disease treatment by reducing hepatotoxicity through intrahepatic fate reprogramming. We identify Kupffer-cell sequestration and lysosomal routing of the smaller hepatocyte-associated fraction as two levels of spatial regulation. The results show that liver accumulation and injury need not change in parallel, establishing intrahepatic trafficking as an actionable design variable rather than a passive consequence of biodistribution.

## Notes

### Competing Interest Statement

The authors have declared no competing interest.

