## Supporting information for "Spatial Reprogramming of Intrahepatic Drug Trafficking by Ferritin Nanocarriers Mitigates Tacrine-Induced Hepatotoxicity"

Email: zhangruofei@ibp.ac.cn (R.Z.); yanxy@ibp.ac.cn (X.Y.); fankelong@ibp.ac.cn (K.F.)


**This PDF file includes:**

Supporting text

Figures S1 to S19

Tables S1 to S3

Legends for Videos S1 to S2

SI References

Uncropped Gels and Blots images (Figures S20 to S21)

### Supporting Information Text

#### Supplementary Results

##### Loading and characterization of HFn-Tac

Iron-core-free human heavy-chain ferritin (HFn) nanocages were expressed and purified as previously reported[1]. To encapsulate tacrine (Tac) within the HFn cavity, we evaluated several commonly used loading strategies, including temperature-based, pH-based, and urea-based methods (Supplementary Fig. 1A). After loading, unencapsulated free Tac was removed, and drug incorporation was first assessed by UV spectroscopy. HFn showed a characteristic absorbance peak at 280 nm, whereas Tac showed a characteristic absorbance peak at 324 nm (Supplementary Fig. 1H). Among the tested methods, only the temperature-based method produced samples with strong absorbance at both 280 and 324 nm after removal of free Tac, indicating successful association of Tac with HFn (Supplementary Figs. 1B–D, Supplementary Table 1). Gel-filtration chromatography further confirmed Tac loading, as the ferritin peak at 280 nm showed a marked increase in absorbance at 324 nm after Tac loading compared with HFn alone (Supplementary Figs. 1E–G). These results demonstrate effective encapsulation of Tac within HFn.

We next optimized the temperature-based loading method by varying loading temperature, reaction time, drug-to-protein ratio, cooling temperature, and other parameters. Loading efficiency was evaluated using the A324/A280 ratio of HFn-Tac obtained under each condition. The condition producing the highest loading efficiency was selected as the final loading parameter set (Supplementary Table 2). The loading process was further scaled up and achieved stable preparation at the 1 L scale.

To more accurately quantify Tac loading, we established a drug-content determination method based on heat-induced Tac release from HFn followed by acetonitrile-mediated protein precipitation. This approach allowed Tac quantification in the supernatant while minimizing interference from HFn encapsulation and the intrinsic absorbance of HFn. Using this method, we found that each HFn nanocage encapsulated more than 100 Tac molecules.

We then characterized the physicochemical properties of HFn before and after Tac loading. Transmission electron microscopy (TEM) and dynamic light scattering (DLS) showed no obvious changes in HFn morphology or hydrodynamic size after Tac loading (Supplementary Figs. 2A,B). Size-exclusion chromatography showed no detectable change in the aggregation state of HFn (Supplementary Fig. 3A), and native PAGE further confirmed that HFn assembly, apparent molecular weight, and charge remained largely unchanged after loading (Supplementary Fig. 3B).

Because HFn is intended to support brain delivery, we examined whether Tac loading affected HFn structure and receptor-binding function. Circular dichroism spectroscopy showed that the secondary structure of HFn was retained after Tac loading (Supplementary Fig. 2C). ELISA-based binding assays further showed that Tac loading did not compromise the affinity of HFn for transferrin receptor 1 (TfR1) (Supplementary Fig. 2D).

We next evaluated the interaction between Tac and HFn, because strong drug-carrier interactions could affect drug release or indicate surface adsorption rather than encapsulation. Isothermal titration calorimetry (ITC) showed no detectable heat change upon addition of Tac to HFn compared with buffer control, suggesting the absence of strong specific interaction between Tac and HFn (Supplementary Fig. 3C). Structural analysis using synchrotron radiation data further revealed no ordered Tac density or direct binding site within HFn. The crystallographic and refinement statistics are shown in Table S3. The root-mean-square deviation of the main chain between HFn-Tac and apo-HFn (PDB ID: 5N27) was 0.12 Å, indicating that Tac loading did not alter the overall HFn structure (Supplementary Fig. 2E).

Drug-release analysis showed that Tac release from HFn was largely pH-independent but temperature-dependent, with higher temperature accelerating release. Compared with free Tac, HFn-Tac exhibited a sustained-release profile, and release approached completion under the tested in vitro conditions (Supplementary Figs. 2F,G). We further confirmed that HFn-Tac retained acetylcholinesterase inhibitory activity comparable to free Tac, indicating that encapsulation did not impair the pharmacological activity of Tac (Supplementary Fig. 2H).

In summary, Tac was stably encapsulated within HFn using a temperature-based loading method. The loading process preserved the structural integrity and TfR1-binding ability of HFn, maintained the acetylcholinesterase inhibitory activity of Tac, and enabled sustained Tac release at physiologically relevant temperatures. These results support subsequent evaluation of the safety and efficacy of the HFn-Tac nanodrug system.

### Supplementary Methods

#### Preparation and characterization of HFn and HFn-Tac

Human heavy-chain ferritin (HFn) was produced in Escherichia coli and purified as previously described. Tac was loaded into the HFn cavity as follows. Briefly, HFn (final concentration 1 mg $mL^{-1}$) and Tac (final concentration 0.461 mg $mL^{-1}$) were added to 50 mM Tris-HCl buffer (pH 8.0) at a molar ratio of 1:1,000. The mixture was thoroughly blended and incubated at 70 °C for 1 h, then allowed to cool naturally to room temperature. Free Tac was removed by dialysis, and the resulting HFn-Tac was transferred to PBS. The final product was concentrated into a stock solution and stored at −80 °C.

HFn and HFn-Tac were characterized by ultraviolet–visible spectrophotometry, size-exclusion chromatography, transmission electron microscopy, dynamic light scattering and native PAGE. Circular dichroism, isothermal titration calorimetry and synchrotron-radiation crystallography were used to assess HFn structure and Tac–HFn interactions. TfR1 binding and AChE activity were measured by ELISA and an enzymatic assay, respectively.

#### Crystallization, data collection, and structural determination

HFn-Tac was concentrated to approximately 10 mg $mL^{-1}$ in 10 mM Tris-HCl (pH 8.0) and 150 mM NaCl. Crystals were grown at 18 °C by hanging-drop vapour diffusion using equal volumes of protein (10 mg $mL^{-1}$) and reservoir solution containing 1.6–2.0 M magnesium chloride and 0.1 M bicine (pH 9.0). Crystals were cryoprotected in reservoir solution containing 25% glycerol and transferred to liquid nitrogen.

Diffraction data were collected at SSRF beamline BL02U1, integrated, and scaled using Aquarium. The structure was determined by molecular replacement using Phaser with a previously reported HFn structure as the search model (PDB ID: 4Y08). The atomic model was built in Coot and refined using Phenix. Model geometry was validated using PROCHECK. Data collection, processing, and refinement statistics are summarized in Table S3. Structural figures were generated using PyMOL.

Data deposition. Atomic coordinates and structure factors have been deposited in the Protein Data Bank under accession code 9VCH (https://doi.org/10.2210/pdb9VCH/pdb).

#### Determination of Tac encapsulation efficiency

A Tac stock solution was prepared in a PBS/acetonitrile mixture at a volume ratio of 2:5 and serially diluted to generate a standard curve. The standard curve was constructed by plotting Tac concentration against UV absorbance at 324 nm.

After the removal of free Tac from the HFn-Tac stock solution, the sample was appropriately diluted, and 200 µL of the diluted solution was collected. The sample was incubated in a 70 °C water bath for 1 h to promote Tac release from the HFn nanocage. Preheated acetonitrile at 70 °C was then added at a volume of 500 µL to denature and precipitate the protein. The mixture was thoroughly mixed and incubated again at 70 °C for 1 h. After centrifugation at 12,000 rpm for 5 min, the supernatant was collected, and its absorbance at 324 nm was measured. Tac concentration was calculated using the standard curve. HFn concentration was determined using a BCA protein assay kit. The Tac loading capacity per HFn molecule was then calculated based on the measured amounts of Tac and HFn.

#### In vitro release study of Tac

HFn-Tac solution containing 2.5 mg $mL^{-1}$ Tac and free Tac solution at an equivalent Tac concentration were each aliquoted at 500 µL and placed into dialysis tubes. Release studies were performed under different conditions, including PBS buffers at pH 5.0, 6.5, and 7.4, and at different temperatures of 4 °C, 25 °C, and 37 °C. At predetermined time points of 0, 5, 20, and 30 min and 1, 1.5, 2, 3, 5, 7, and 17 h, the amount of Tac remaining inside the dialysis tubes was measured. The absorbance value at time 0 was defined as 100%, and the remaining Tac at each time point was normalized to this initial value to generate the release curves.

#### Biophysical characterization of HFn and HFn-Tac

Transmission electron microscopy (TEM). HFn and HFn-Tac samples (20 μL; 0.1 mg $mL^{-1}$) were applied to copper grids pretreated with a Plasma Cleaner HPDC32G, stained with 1% uranyl acetate for 1 min and imaged using a Spirit 120 kV transmission electron microscope (FEI, USA).

Dynamic light scattering (DLS). The hydrodynamic diameter of ferritin samples (20 μL; 0.1 mg $mL^{-1}$) was measured at 25 °C using a DynaPro Titan with a temperature-controlled microsampler (Wyatt Technology, USA).

Circular dichroism (CD). Spectra of samples (0.1 mg $mL^{-1}$ in PBS) were acquired at 25 °C from 260 to 200 nm at 0.1-nm resolution using a Chirascan-plus spectrometer and a quartz cell with a 1-cm path length (Applied Photophysics, UK).

Size-exclusion chromatography (SEC). Samples were analysed using a HiLoad 16/600 Superdex 200 prep-grade column connected to an ÄKTA Avant 150 system (GE Healthcare, UK).

Ultraviolet–visible spectrophotometry (UV–Vis). Spectra were acquired at 25 °C using a U-3900 spectrophotometer with a 1-cm path length (Hitachi High-Tech Instruments, Japan).

Isothermal titration calorimetry (ITC). HFn (5 mg $mL^{-1}$) and Tac (0.0702 mg $mL^{-1}$) were prepared in Tris-HCl buffer and analysed using a MicroCal instrument (USA).

#### Analysis of TfR1 receptor affinity by ELISA

HFn and HFn-Tac were serially diluted from 40 µg $mL^{-1}$ stock solutions, and 100 µL of each dilution was added to ELISA plates. Plates were incubated overnight at 4 °C, washed, and blocked with 2.5% BSA at 37 °C for 1 h. After washing, TfR1 solution at 2 µg $mL^{-1}$ was added to each well, and plates were incubated at 37 °C for 1 h. Plates were then washed and incubated with anti-TfR1 antibody at 1 µg $mL^{-1}$ at 37 °C for 2 h. After another wash, anti-mouse IgG diluted at 1:5000 was added, and plates were incubated at 37 °C for 2 h. After washing, 100 µL of TMB Single-Component Substrate Solution was added to each well, and plates were incubated at room temperature in the dark for 15 min. The reaction was stopped by adding 50 µL of stop solution containing 20% $H_2SO_4$ to each well. Optical density (OD) was measured at 450 nm using a SpectraMax M4 ELISA reader (Thermo Fisher, USA).

#### AChE activity measurement

Acetylcholinesterase (AChE) activity was measured using an AChE assay kit according to the manufacturer’s instructions.

For the in vitro enzymatic assay, electric eel acetylcholinesterase was diluted in 50 mM Tris-HCl buffer (pH 8.0) to a final concentration of 0.8 U $mL^{-1}$ and kept on ice before use. An 80 µL aliquot of the enzyme solution was incubated with 40 µL of free Tac or HFn-Tac at final Tac-equivalent concentrations of $1 \times 10^{-3}$, $1 \times 10^{-4}$, $1 \times 10^{-5}$, $1 \times 10^{-6}$, $1 \times 10^{-7}$, or 0 M at 37 °C for 30 min. AChE activity was then measured according to the kit protocol.

For the cellular AChE activity assay, PC12 cells were harvested and transferred into 1.5 mL centrifuge tubes at $1.25 \times 10^{6}$ cells per tube. Cells were centrifuged, the supernatant was discarded, and 250 µL of serum-free medium containing free Tac or HFn-Tac at Tac-equivalent concentrations of 1000 or 2000 µM was added (n = 4). Cells were incubated at 37 °C for 1.5 h and then processed for AChE activity measurement according to the kit protocol.

For the in vivo AChE activity assay, ICR mice were injected via the tail vein with free Tac or HFn-Tac at a Tac-equivalent dose of 2.5 mg $kg^{-1}$. At 3 h after administration (n = 3), mice were euthanized, and brain tissues were collected. Approximately 0.1 g of brain tissue was homogenized in 1.0 mL of AChE extraction solution on ice. The homogenate was centrifuged at 8000 × g at 4 °C for 10 min, and the supernatant was collected. AChE activity was then measured according to the kit protocol.

#### Labeling of HFn

HFn was labeled with the fluorescent dye Cy5.5 or FITC as follows. The Cy5.5-NHS ester (GE Healthcare) or FITC was dissolved in dry DMSO and added to the HFn solution (0.1 M $NaHCO_3$, pH 9.0). The mixture was gently stirred overnight at 4 °C in the dark and then purified by ultrafiltration to remove the free dye. The concentration of labeled Cy5.5 and FITC was determined using a NanoDrop spectrophotometer, and the concentration of HFn was determined using a BCA assay kit.

#### Evaluation of the extension to other hepatotoxic payloads

Preparation and characterization of HFn-Epi. Epi was loaded using the Tac-loading procedure. HFn (1 mg $mL^{-1}$) and Epi (0.25 mg $mL^{-1}$) were mixed in 50 mM Tris-HCl (pH 8.0), incubated at 70 °C for 1 h and cooled to room temperature. Free Epi was removed by dialysis, and HFn-Epi was transferred to PBS, concentrated and stored at −80 °C.

Determination of animal tolerance: Eight-week-old male BALB/c mice were injected with different concentrations (15 mg $kg^{-1}$, 22.5 mg $kg^{-1}$, 30 mg $kg^{-1}$, 45 mg $kg^{-1}$ and 60 mg $kg^{-1}$) of HFn-Epi and Epi via the tail vein. The mortality of mice within two weeks was counted.

Assessment of HFn-Epi hepatotoxicity. Eight-week-old male BALB/c mice received intravenous Epi or HFn-Epi (Epi-equivalent dose, 30 mg $kg^{-1}$). Blood was collected at 24, 48 and 72 h for ALT and AST measurement. For Kupffer-cell depletion, mice were injected intraperitoneally with clodronate liposomes and, 24 h later, received intravenous Epi or HFn-Epi (30 mg $kg^{-1}$). Blood was collected 48 h after drug administration for ALT measurement (n = 5).

Cellular safety assessment. HepG2 cells were seeded in 96-well plates at $1 \times 10^{4}$ cells per well for 24 h, treated with Epi or HFn-Epi (0–80 µg $mL^{-1}$; n = 3) for 24, 48, 72 or 96 h, and analysed using CCK-8. $IC_{50}$ values were fitted using GraphPad Prism 8.0.

Preparation and characterization of HFn-Dox. Dox was loaded using the Tac-loading procedure. HFn (1 mg $mL^{-1}$) and Dox (0.25 mg $mL^{-1}$) were mixed in 50 mM Tris-HCl (pH 8.0), incubated at 70 °C for 1 h and cooled to room temperature. Free Dox was removed by dialysis, and HFn-Dox was transferred to PBS, concentrated and stored at −80 °C.

Assessment of Dox hepatotoxicity. Eight-week-old male BALB/c mice received intravenous free Dox, HFn-Dox or Doxil (Dox-equivalent dose, 20 mg $kg^{-1}$). Blood was collected at 24 h for ALT and AST measurement.

For Kupffer-cell depletion, male 8-week-old BALB/c mice were injected intraperitoneally with clodronate liposomes and, 24 h later, received intravenous free Dox, HFn-Dox or Doxil (Dox-equivalent dose, 20 mg $kg^{-1}$). Blood was collected 24 h after drug administration for ALT measurement ($n = 5$).

For flow-cytometric analysis, male 8-week-old BALB/c mice received intravenous HFn-Dox or Doxil (Dox-equivalent dose, 20 mg $kg^{-1}$). After 3 h, hepatocytes and Kupffer cells were isolated in situ, stained with an F4/80 antibody and analysed by flow cytometry to quantify Dox-associated fluorescence in each cell population.

### Figures

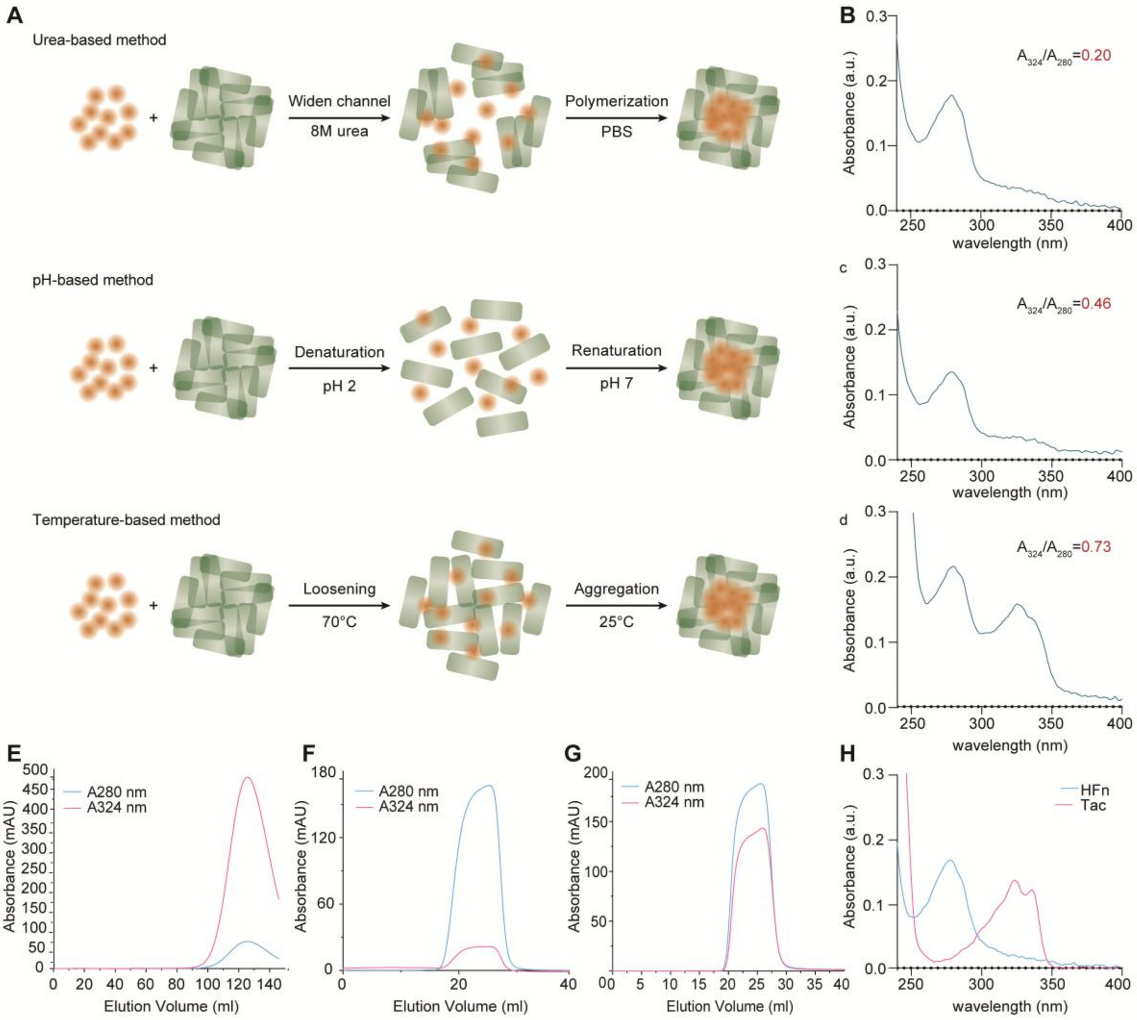



**Fig. S1.** Optimization of Tac loading into HFn. (**A**) Schematic illustration of the preparation of HFn-Tac nanoparticles. (**B–D**) UV absorption spectra of HFn-Tac samples prepared using different loading methods: **B**, urea-based method; **C**, pH-based method; **D**, temperature-based method. (**E–G**), Size-exclusion chromatography (SEC) profiles of Tac, HFn, and HFn-Tac: **E**, Tac; **F**, HFn; **G**, HFn-Tac. **H**, UV absorption spectra of HFn and Tac.

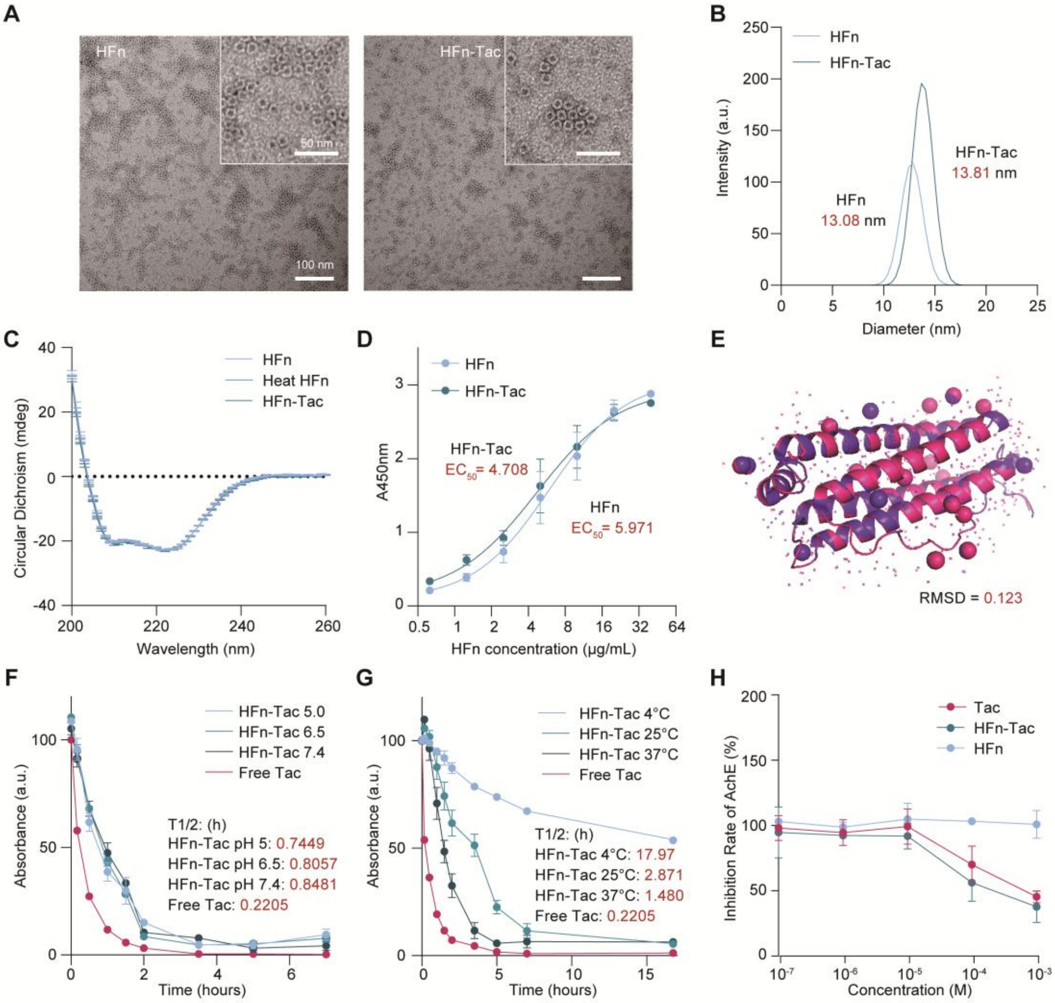


**Fig. S2.** Preparation and characterization of HFn-Tac. (**A**) TEM images of HFn and HFn-Tac. Scale bar, 50 nm. (**B**) DLS profiles of HFn and HFn-Tac. (**C**) Circular-dichroism spectra of HFn, heat-treated HFn and HFn-Tac (n = 3). (**D**) TfR1-binding curves for HFn and HFn-Tac determined by ELISA (n = 3). (**E**) Structural comparison of HFn and HFn-Tac. (**F**) Tac release from HFn-Tac at different pH values (n = 3). (**G**) Tac release from HFn-Tac at different temperatures (n = 3). (**H**) Inhibition of AChE activity by free Tac, HFn-Tac and HFn (n = 3).

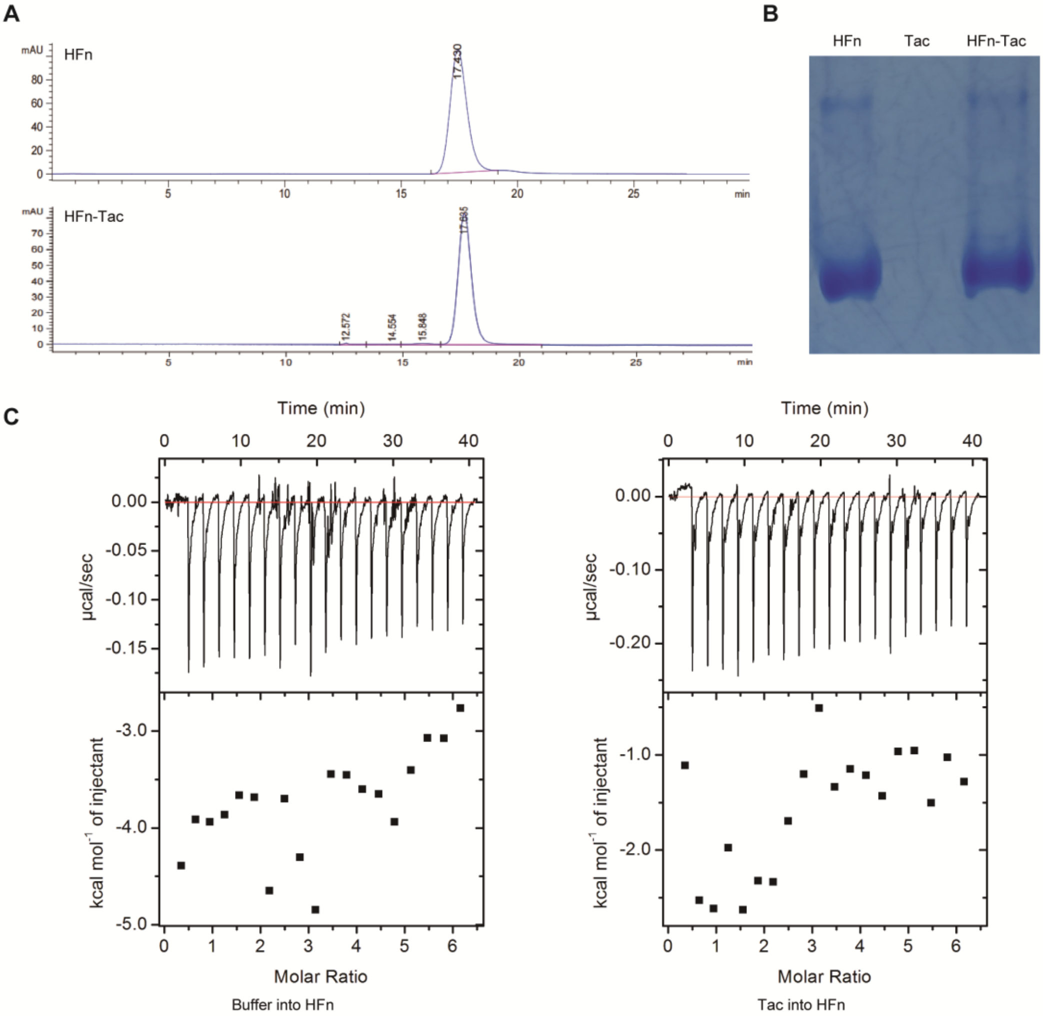



**Fig. S3.** Analysis of the interaction between HFn and Tac. (**A**) SEC profiles of HFn and HFn-Tac. (**B**) Native PAGE analysis of HFn, Tac, and HFn-Tac. (**C**) ITC analysis of heat changes associated with Tac–HFn interaction.

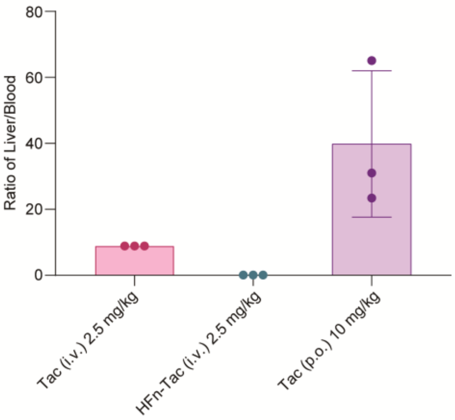


**Fig. S4.** Liver-to-blood ratios of Tac in different treatment groups.

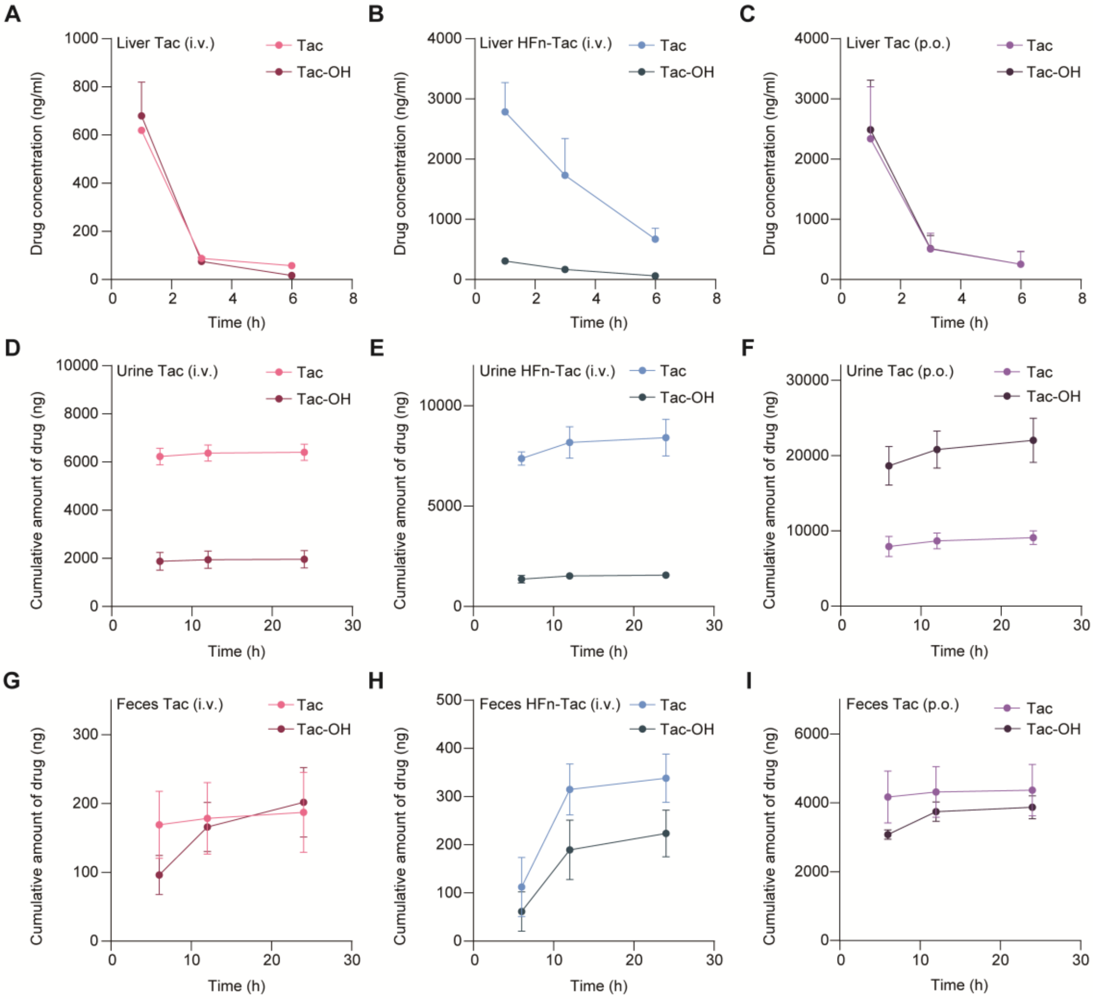


**Fig. S5.** Quantification of Tac and its metabolite Tac-OH in different dosing groups. (**A-C**), Tac and Tac-OH levels in the liver after administration of **A**, free Tac (i.v., 2.5 mg $kg^{-1}$), **B**, HFn-Tac (i.v., 2.5 mg $kg^{-1}$), or **C**, free Tac (p.o., 10 mg $kg^{-1}$). (**D-F**) Tac and Tac-OH levels in urine after administration of **D**, free Tac (i.v., 2.5 mg $kg^{-1}$), **E**, HFn-Tac (i.v., 2.5 mg $kg^{-1}$), or **F**, free Tac (p.o., 10 mg $kg^{-1}$). (**G-I**) Tac and Tac-OH levels in feces after administration of **G**, free Tac (i.v., 2.5 mg $kg^{-1}$), **H**, HFn-Tac (i.v., 2.5 mg $kg^{-1}$), or **I**, free Tac (p.o., 10 mg $kg^{-1}$). n = 3 per group.

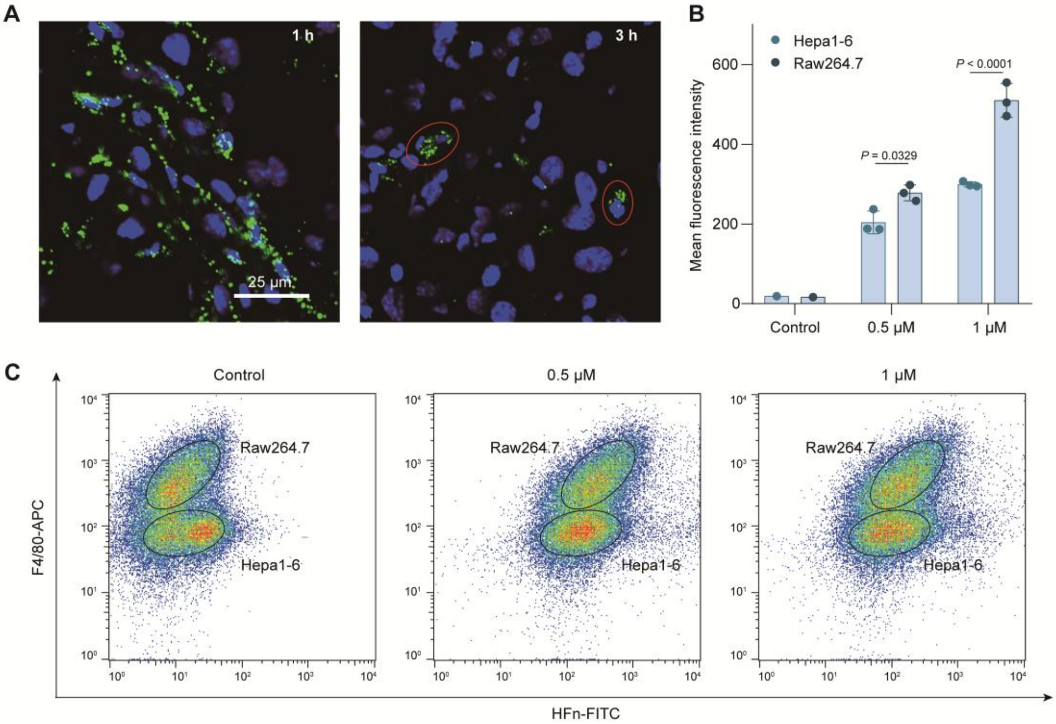


**Fig. S6.** Differential uptake of HFn by hepatic and macrophage-like cells. (**A**) Distribution of Cy5.5-labeled HFn in liver tissue. Green, HFn (Cy5.5); blue, nuclei (DAPI). Scale bar, 25 μm. (**B,C**) Quantitative analysis of HFn uptake after incubation with Hepa1-6 cells or RAW264.7 cells ($n = 3$). P values were calculated using two-way ANOVA with Bonferroni correction in **B**.

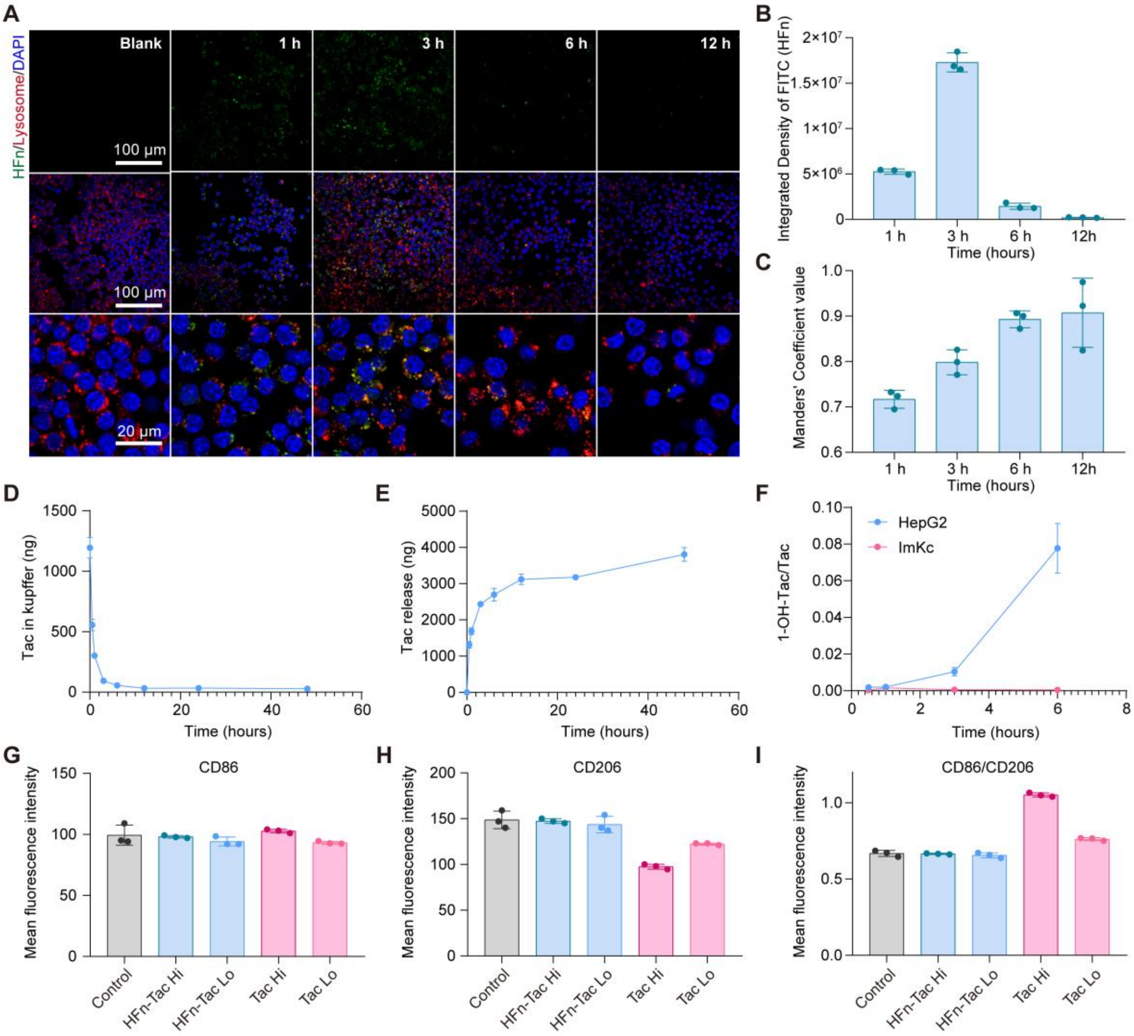


**Fig. S7.** Effects of HFn-Tac uptake on Kupffer cells. (**A**) Time-course localization of FITC-labeled HFn in ImKC cells. Green, HFn (FITC); red, lysosomes (LysoTracker); blue, nuclei (DAPI). Scale bars, 100 µm and 20 µm. (**B**) Time-dependent quantification of intracellular HFn in ImKC cells. (**C**) Colocalization of HFn with lysosomes in ImKC cells over time. (**D,E**) Tac release from ImKC cells after HFn-Tac uptake (n = 3): **D**, residual Tac in cells; **E**, accumulated Tac in the culture supernatant. (**F**) Relative Tac-OH formation in hepatocytes and ImKC cells under matched treatment conditions. (**G-I**) Polarization analysis of ImKC cells after treatment with free Tac or HFn-Tac (n = 3): **G**, CD86 fluorescence intensity; **H**, CD206 fluorescence intensity; **I**, CD86/CD206 fluorescence ratio.

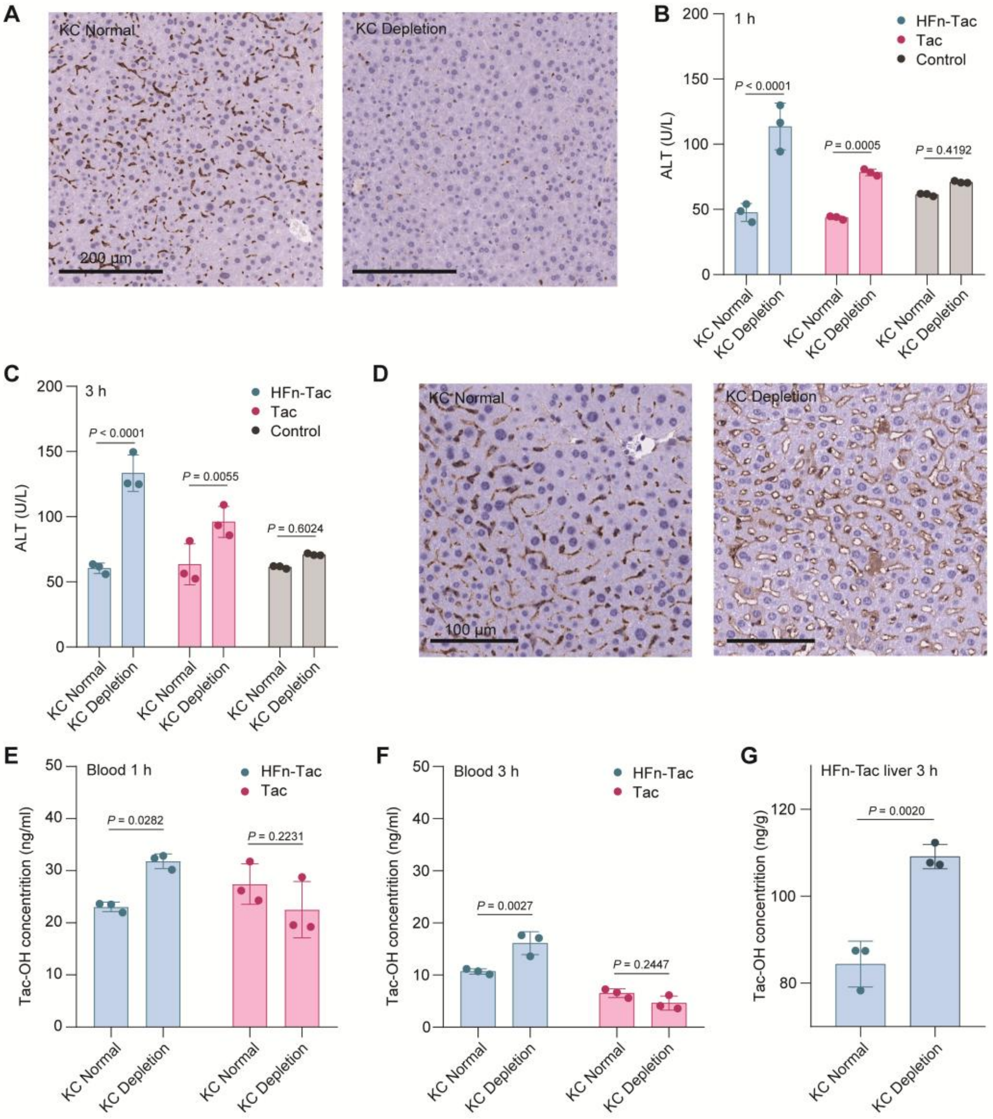



**Fig. S8.** Effects of Kupffer-cell depletion on hepatotoxicity and Tac metabolism. (**A**) Depletion efficiency of Kupffer cells after clodronate-liposome treatment. Scale bar, 200 μm. (**B,C**) Effects of Tac and HFn-Tac on serum ALT levels before and after Kupffer-cell depletion (n = 3): **B**, ALT at 1 h after administration; **C**, ALT at 3 h after administration. (**D**) Changes in HFn localization in liver tissue before and after Kupffer-cell depletion. Scale bar, 200 μm. (**E-G**) Tac-OH levels before and after Kupffer-cell depletion (n = 3): **E**, blood Tac-OH concentration at 1 h after administration; **F**, blood Tac-OH concentration at 3 h after administration; **G**, liver Tac-OH concentration at 3 h after administration. KC, Kupffer cell. P values were calculated using two-way ANOVA with Bonferroni correction (**B,C,E-G**).

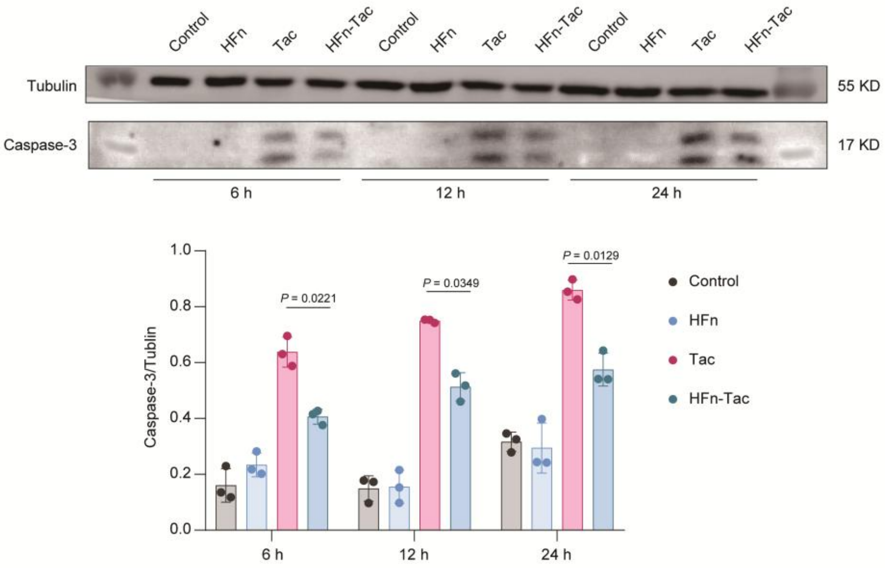


**Fig. S9.** Cleaved caspase-3 expression in HepG2 cells after treatment with control, HFn, Tac or HFn-Tac for 6, 12 or 24 h. Upper, representative immunoblot; lower, densitometric quantification normalized to tubulin (n = 3). P values were calculated by two-way ANOVA with Bonferroni correction.

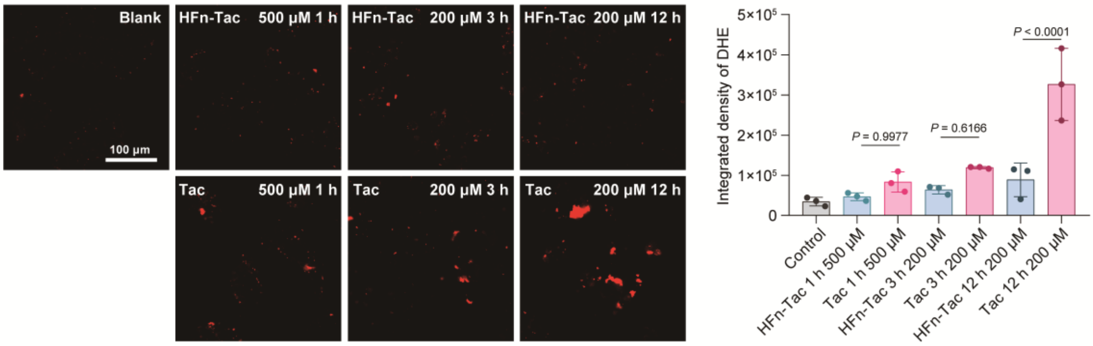


**Fig. S10.** DHE staining and quantification of DHE-derived red fluorescence in HepG2 cells after Tac or HFn-Tac treatment (n = 3). Red, oxidized DHE fluorescence. Scale bar, 100 μm. P values were calculated using one-way ANOVA with Tukey’s posttests.

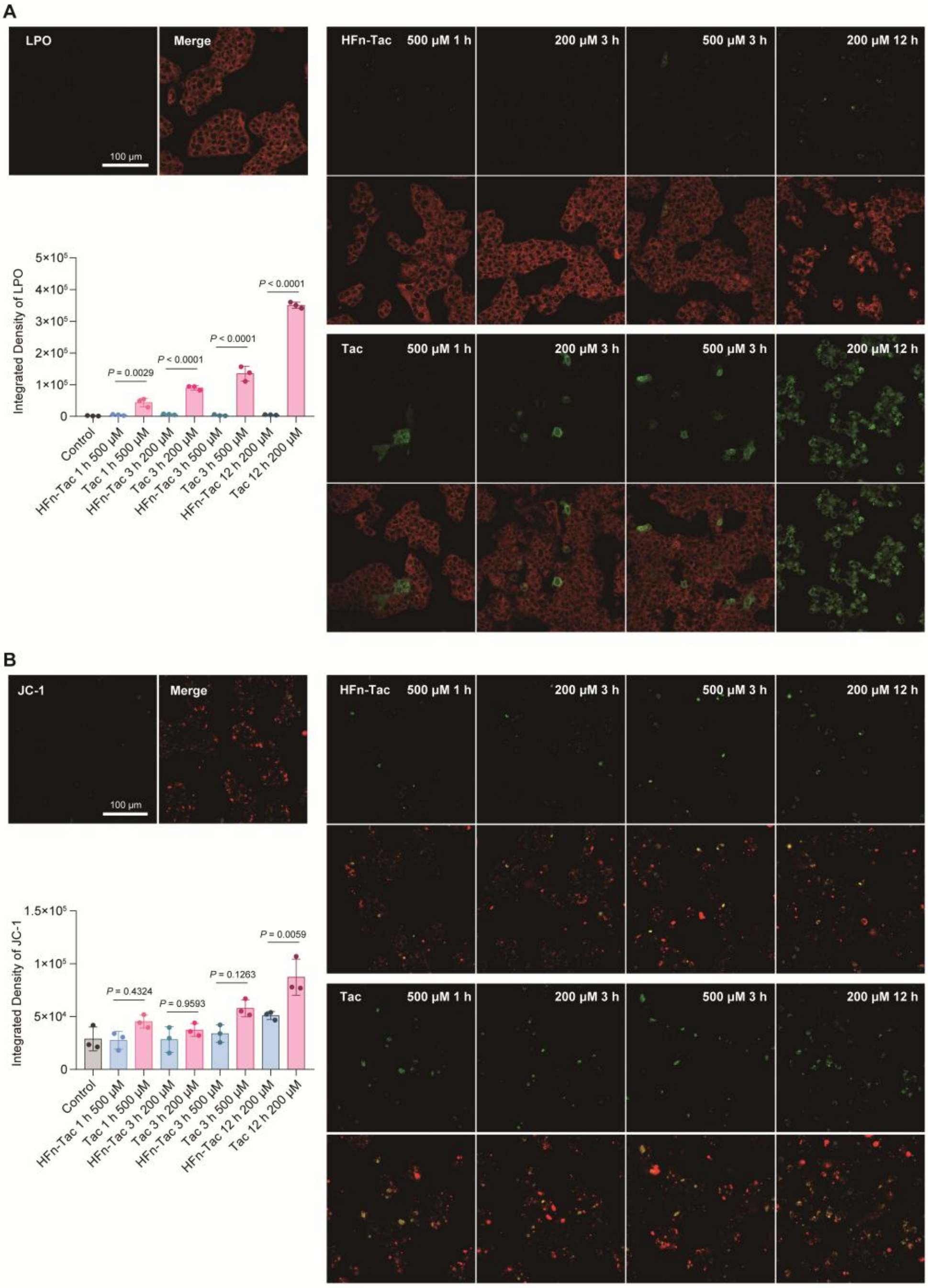



**Fig. S11.** Cellular oxidative stress analysis in HepG2 cells. (**A**) Lipid peroxidation analysis in HepG2 cells after the indicated treatments (n = 3). Red, reduced probe signal; green, oxidized probe signal. Scale bar, 100 μm. (**B**) JC-1 analysis of mitochondrial membrane potential in HepG2 cells after the indicated treatments (n = 3). Red, JC-1 aggregates in cells with high mitochondrial membrane potential; green, JC-1 monomers in cells with low mitochondrial membrane potential. Scale bar, 100 μm. P values were calculated using one-way ANOVA with Tukey’s posttests.

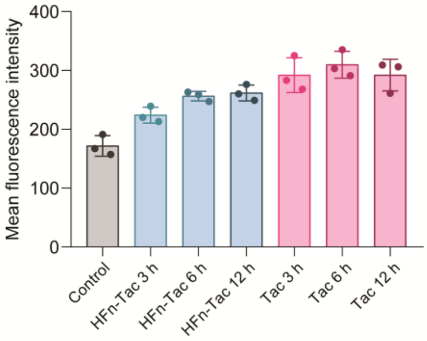


**Fig. S12.** LysoTracker fluorescence analysis of lysosomal status in HepG2 cells after Tac or HFn-Tac treatment (n = 3).

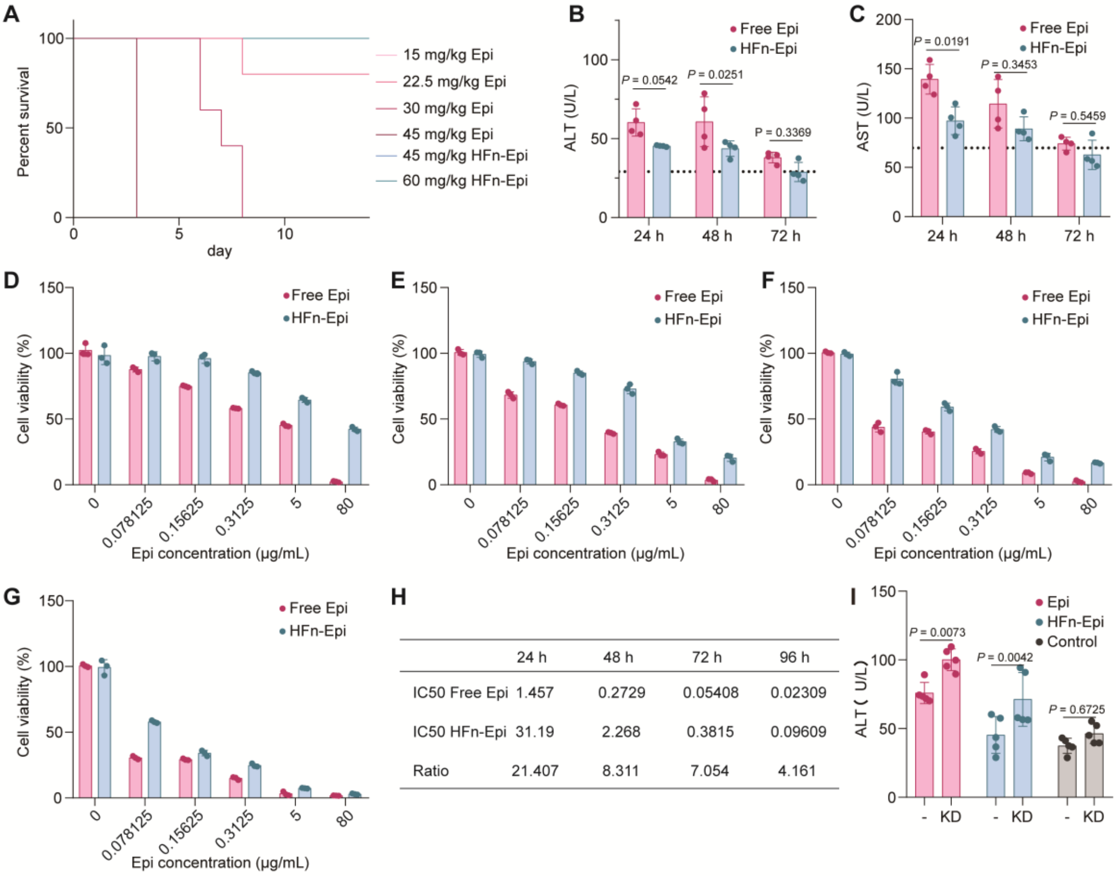


**H**

| | 24 h | 48 h | 72 h | 96 h |
| --- | --- | --- | --- | --- |
| IC50 Free Epi | 1.457 | 0.2729 | 0.05408 | 0.02309 |
| IC50 HFn-Epi | 31.19 | 2.268 | 0.3815 | 0.09609 |
| Ratio | 21.407 | 8.311 | 7.054 | 4.161 |

**Fig. S13.** Extension of the hepatoprotective effect to HFn-Epi. (**A**) Mortality of mice after intravenous administration of free Epi or HFn-Epi. (**B,C**) Serum ALT and AST levels after single-dose administration of free Epi or HFn-Epi (n = 4): **B**, ALT; **C**, AST. (**D-G**) CCK-8 analysis of HepG2 cell viability after treatment with free Epi or HFn-Epi for different durations (n = 3): **D**, 24 h; **E**, 48 h; **F**, 72 h; **G**, 96 h. (**H**) IC50 values calculated from the CCK-8 assay. (**I**) Effect of Kupffer-cell depletion on HFn-Epi-mediated reduction of Epi-induced hepatotoxicity at 48 h after administration (n = 5). P values were calculated using two-way ANOVA with a Bonferroni correction (**B-C, I**).

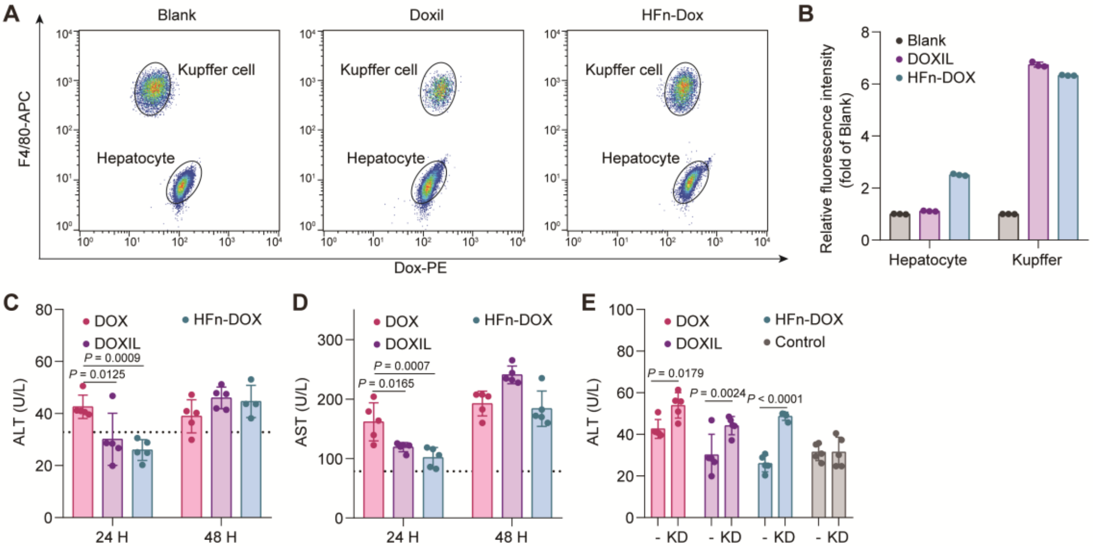



**Fig. S14.** Evaluation of nanocarrier-associated Dox distribution and hepatotoxicity. (**A**,**B**) Flow-cytometric analysis and quantification of Dox-associated fluorescence in hepatocytes and Kupffer cells after administration of free Dox, HFn-Dox or Doxil. (**C**,**D**) Serum ALT and AST after single-dose administration of the indicated Dox formulations (n = 5): **C** ALT; **D**, AST. (**E**) Effect of Kupffer-cell depletion on Dox-formulation-associated hepatotoxicity at 24 h (n = 5). P values were calculated by two-way ANOVA with Bonferroni correction (**C–E**).

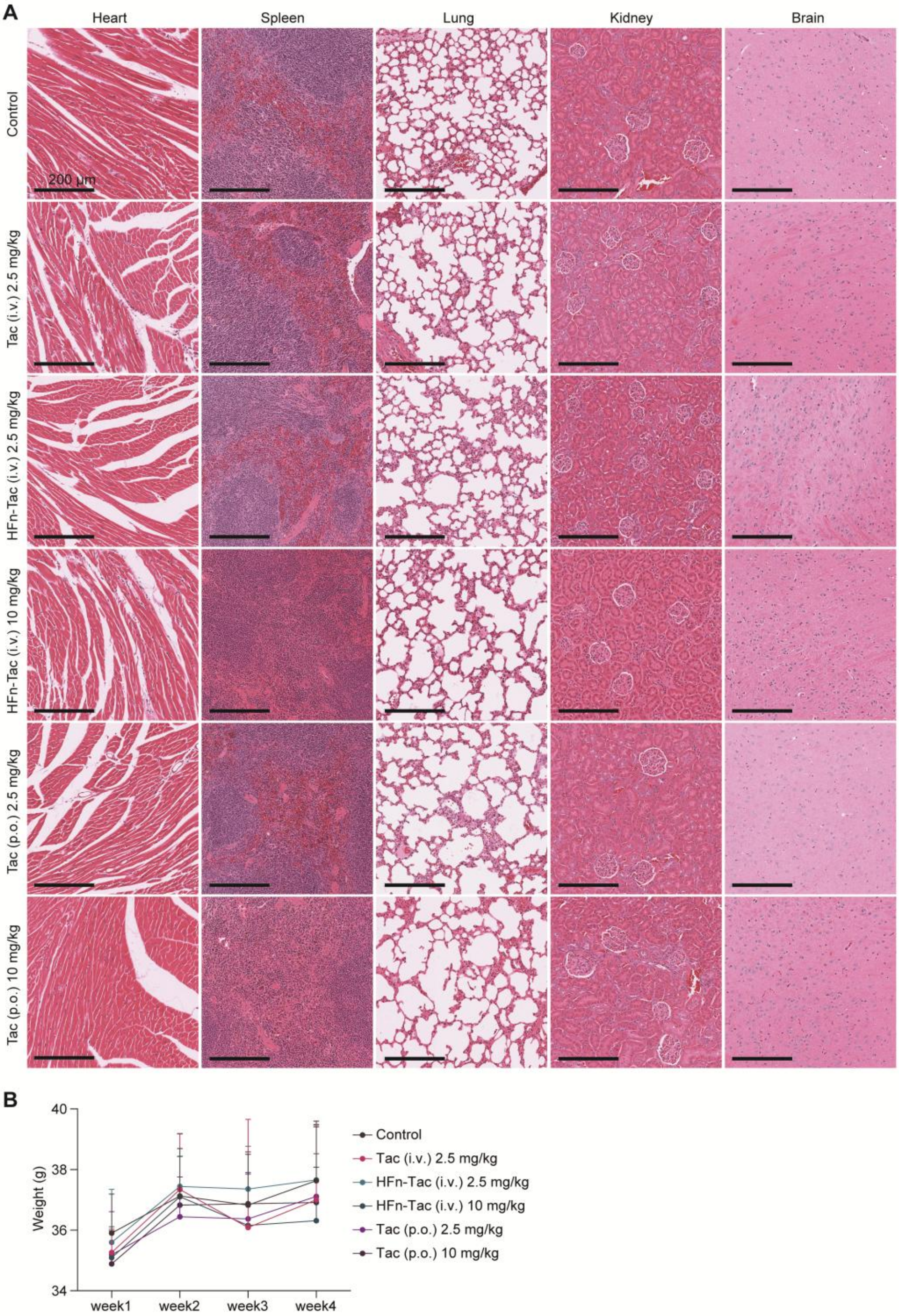


**Fig. S15.** Safety assessment after repeated administration. (**A**) Representative H&E staining images of major tissues from different treatment groups after repeated administration. Scale bar, 200 μm. (**B**) Changes in body weight of mice in different groups during the process of multiple administrations (n = 6).

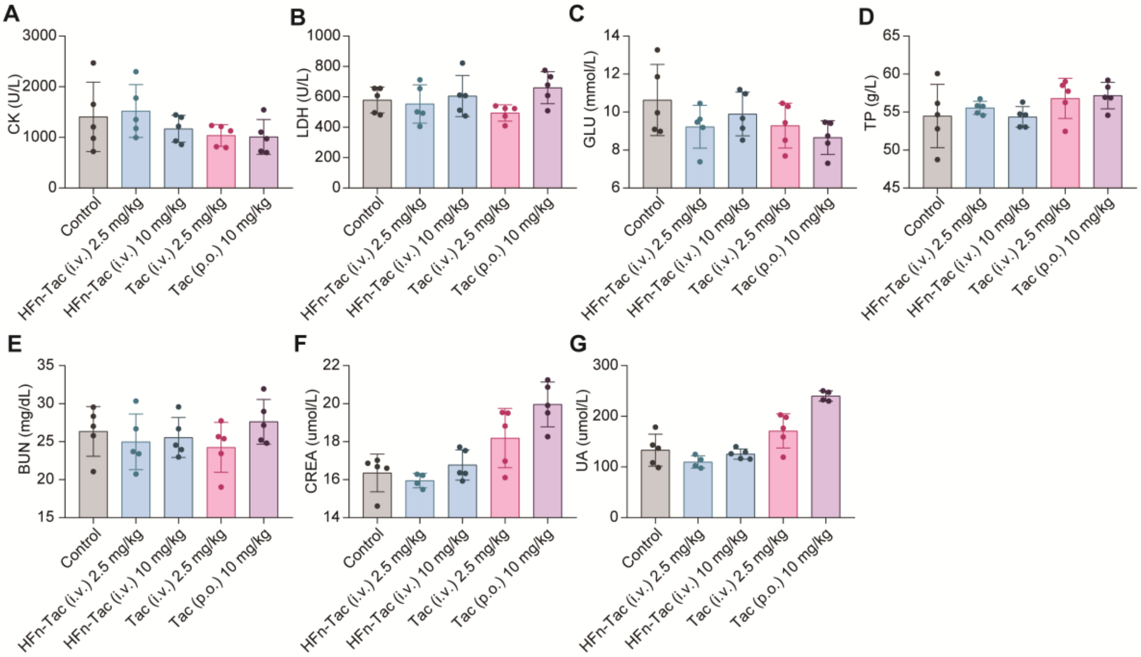


**Fig. S16.** Serum biochemical analysis after repeated administration. Serum levels of CK, LDH, GLU, TP, BUN, CREA, and UA were measured in different treatment groups after repeated administration ($n = 5$).

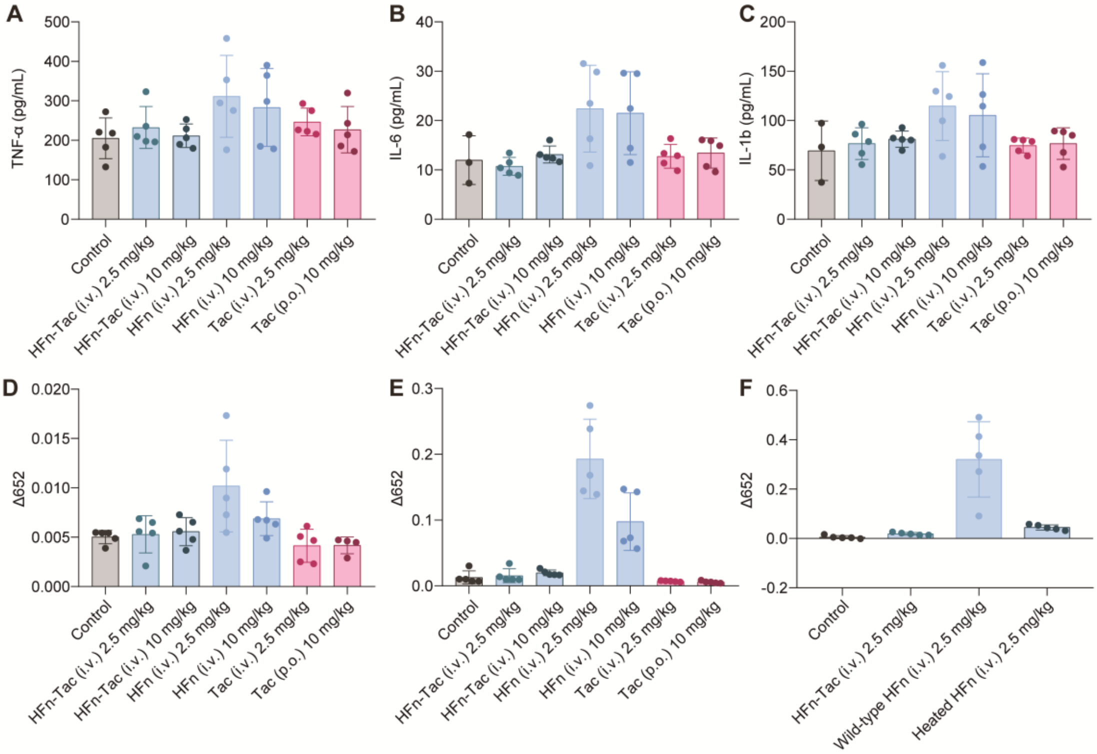


**Fig. S17.** Evaluation of immunogenicity and inflammatory responses after repeated HFn-Tac administration. (**A–C**) Inflammatory cytokine levels in mouse liver tissue after repeated administration (n = 5): **A**, TNF-α; **B**, IL-6; **C**, IL-1β. (**D–F**) Serum anti-HFn antibody levels after repeated administration: **D**, anti-HFn antibody levels at week 1; **E**, anti-HFn antibody levels at week 5; **F**, comparison of anti-HFn antibody levels induced by different HFn-containing treatment regimens (n = 5). Treatment groups are labelled directly in each panel and include control, HFn-Tac, HFn-only, free-Tac, wild-type-HFn and heat-treated-HFn comparators, as applicable (n = 5).

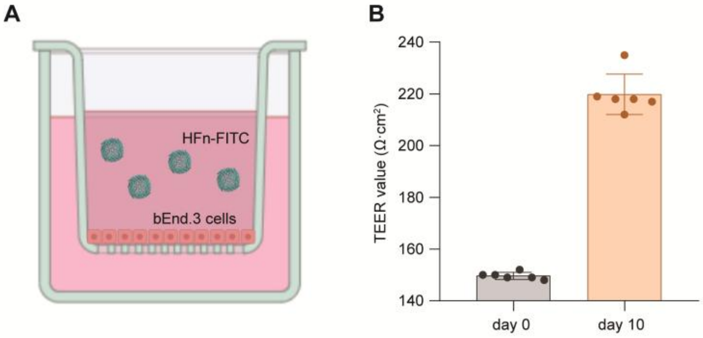


**Fig. S18.** Validation of the BBB model. (**A**) Schematic illustration of the in vitro blood-brain barrier (BBB) model. (**B**) Transendothelial electrical resistance (TEER) of the BBB model measured on the final day of culture (n = 3), expressed as $\Omega \cdot cm^2$.

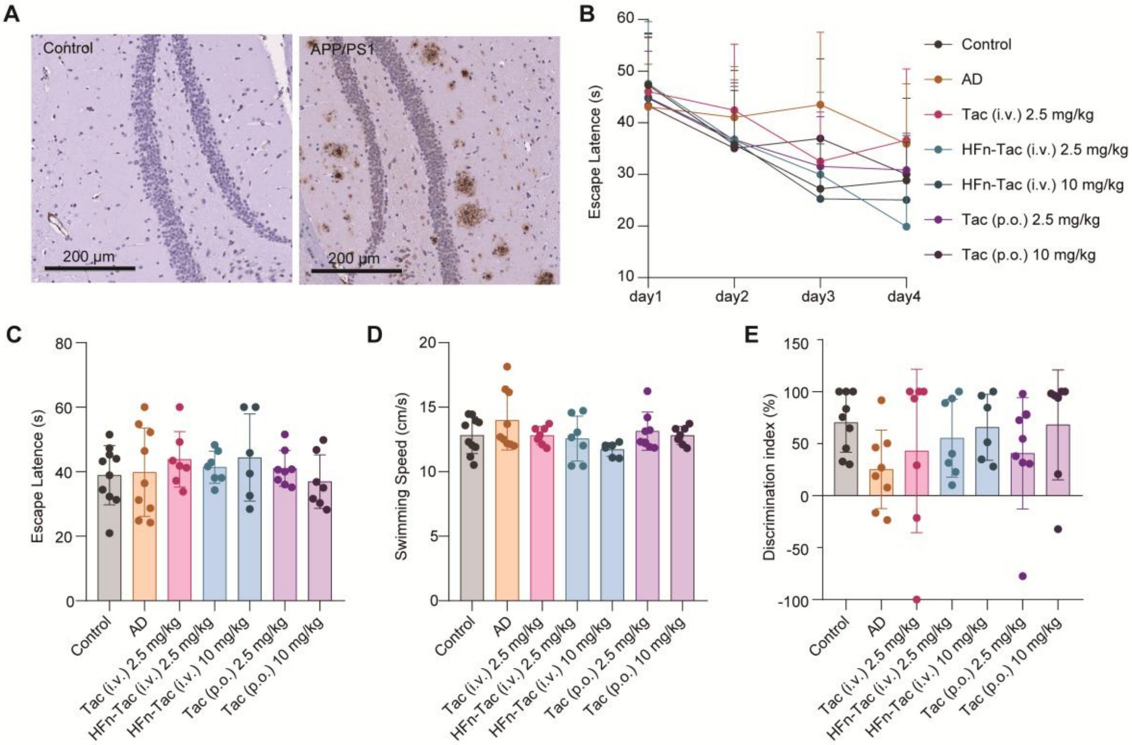


**Fig. S19.** Behavioural assessment in APP/PS1 mice. (**A**) Aβ-plaque staining in brain sections from C57BL/6J and APP/PS1 mice. Scale bar, 200 µm. (**B**) Escape latency during hidden-platform training in the Morris water maze. (**C,D**) Visible-platform latency and swimming speed. (**E**) Discrimination index in the novel-object-recognition test. Group sizes: control, n = 10; APP/PS1, n = 9; Tac (i.v., 2.5 mg $kg^{-1}$), n = 7; HFn-Tac (i.v., 2.5 mg $kg^{-1}$), n = 7; HFn-Tac (i.v., 10 mg $kg^{-1}$), n = 6; Tac (p.o., 2.5 mg $kg^{-1}$), n = 8; and Tac (p.o., 10 mg $kg^{-1}$), n = 7.

### Tables

**Table S1.** Evaluation of methods for loading tacrine into ferritin.

| Method | HFn/Tac | Temperature | Condition | Time | A324/A280 |
| --- | --- | --- | --- | --- | --- |
| **HFn** | | 25 °C | pH 8.0 | / | 0.11 |
| **Urea** | 1:500 | 25 °C | 8 M Urea | 1 h | 0.20 |
| | 1:500 | 70 °C | 8 M Urea | 1 h | 0.36 |
| **pH** | 1:500 | 25 °C | pH = 2 | 30 min | 0.26 |
| | 1:500 | 25 °C | pH = 4 | 30 min | 0.25 |
| | 1:500 | 25 °C | pH = 10 | 30 min | 0.46 |
| | 1:500 | 25 °C | pH = 12 | 30 min | 0.46 |
| **Temperature** | 1:500 | 50 °C | pH = 8.0 | 2 h | 0.65 |
| | 1:500 | 60 °C | pH = 8.0 | 2 h | 0.68 |

**Table S2.** Optimization of loading conditions for the temperature-based method.

| Temperature | HFn: Tac | Time | Cooling Temperature | A324/A280 |
| --- | --- | --- | --- | --- |
| 50 °C | 1:500 | 2 h | 25 °C | 0.65 |
| 60 °C | 1:500 | 2 h | 25 °C | 0.68 |
| 70 °C | 1:500 | 2 h | 25 °C | 0.72 |
| 80 °C | 1:500 | 2 h | 25 °C | 0.44 |
| 90 °C | 1:500 | 2 h | 25 °C | 0.34 |
| 70 °C | 1:1,000 | 2 h | 25 °C | 0.88 |
| 70 °C | 1:1,250 | 2 h | 25 °C | 0.91 |
| 70 °C | 1:1,000 | 1 h | 25 °C | 1.01 |
| 70 °C | 1:1,000 | 2 h | 25 °C | 0.95 |
| 70 °C | 1:1,000 | 2 h | 4 °C | 0.91 |
| 70 °C | 1:1,000 | 3 h | 25 °C | 0.96 |
| 70 °C | 1:1,000 | 4 h | 25 °C | 0.97 |

**Table S3.** Data collection and refinement statistics of the HFn-Tac crystals.

| | |
| --- | --- |
| **PDB code** | 9VCH |
| **Wavelength** | 0.97914 |
| **Resolution range** | 30.59 - 1.7 (1.761 - 1.7) |
| **Space group** | F 4 3 2 |
| **Unit cell** | 183.57 183.57 183.57 90 90 90 |
| **Total reflections** | 644567 (56846) |
| **Unique reflections** | 25635 (2274) |
| **Multiplicity** | 25.1 (25.0) |
| **Completeness (%)** | 86.23 (78.77) |
| **Mean I/sigma(I)** | 26.86 (5.34) |
| **Wilson B-factor** | 20.04 |
| **R-merge** | 0.1381 (0.691) |
| **R-meas** | 0.141 (0.7054) |
| **R-pim** | 0.02811 (0.1396) |
| **CC1/2** | 0.999 (0.899) |
| **CC*** | 1 (0.973) |
| **Reflections used in refinement** | 25616 (2274) |
| **Reflections used for R-free** | 1230 (111) |
| **R-work** | 0.142 (0.1778) |
| **R-free** | 0.180 (0.2562) |
| **CC(work)** | 0.971 (0.925) |
| **CC(free)** | 0.966 (0.861) |
| **Number of non-hydrogen atoms** | 1915 |
| **macromolecules** | 1594 |
| **ligands** | 26 |
| **solvent** | 295 |
| **Protein residues** | 173 |
| **RMS(bonds)** | 0.009 |
| **RMS(angles)** | 1.16 |
| **Ramachandran favored (%)** | 98.25 |
| **Ramachandran allowed (%)** | 1.75 |
| **Ramachandran outliers (%)** | 0.00 |
| **Rotamer outliers (%)** | 0.58 |
| **Clashscore** | 6.25 |
| **Average B-factor** | 25.03 |
| **macromolecules** | 21.57 |
| **ligands** | 48.81 |
| **solvent** | 40.90 |

Statistics for the highest-resolution shell are shown in parentheses.

**Video S1 (separate file).** Video of HFn distribution and Kupffer cells co-localization modeling methods in mouse liver. Red: HFn (Cy5.5). Green: Kupffer cells (F4/80). Yellow: HFn and Kupffer cell co-localization.

**Video S2 (separate file).** Comparison video of co-localization of HFn and Kupffer cells at 1, 3, 6, and 12 h intervals. Red: HFn (Cy5.5). Green: Kupffer cells (F4/80). Yellow: HFn and Kupffer cell co-localization.

### Uncropped Gels and Blots images

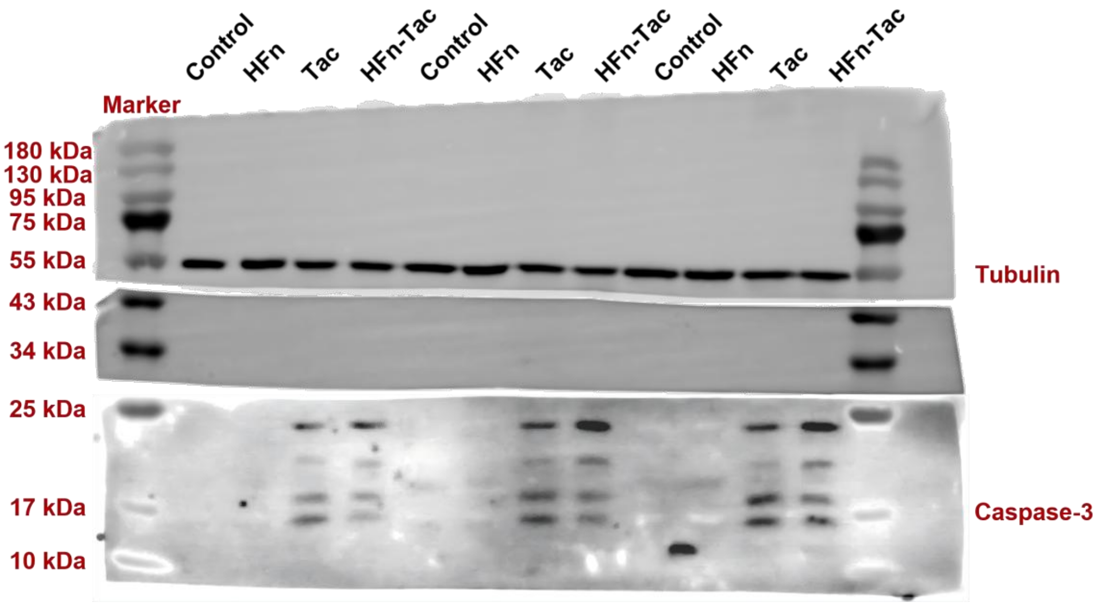


**Fig. S20.** Uncropped western blot images. Representative uncropped western blot images corresponding to the blots shown in Fig. S9, including Caspase-3 and Tubulin.

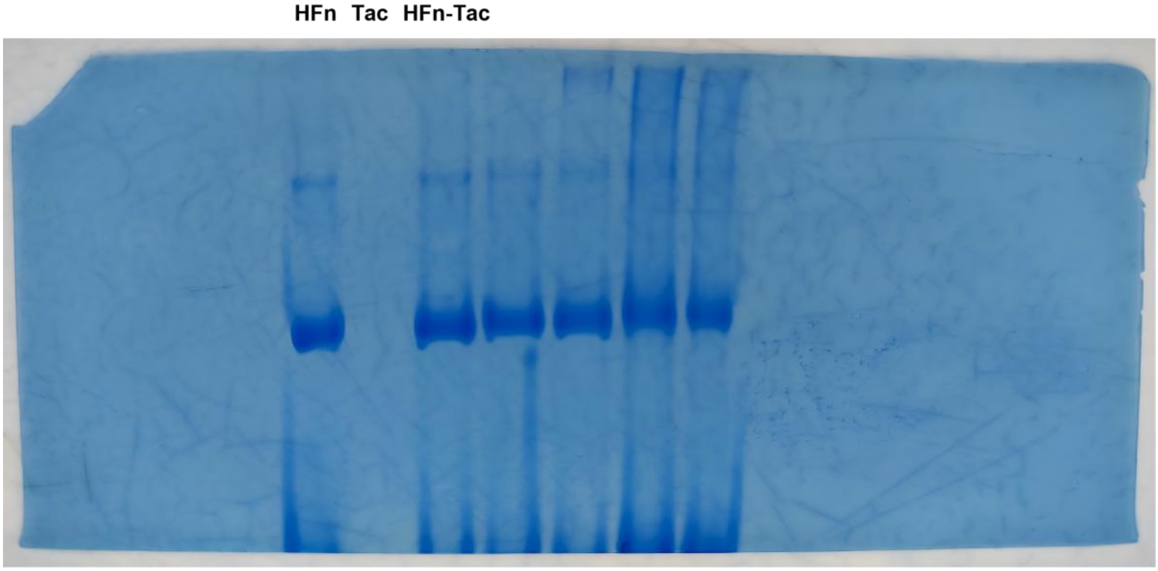


**Fig. S21.** Uncropped Native PAGE. Representative uncropped Native PAGE images corresponding to the blots shown in Fig. S3.
